# Mitochondrial protein synthesis drives the metabolic maturation for early cortical neuronal development

**DOI:** 10.64898/2026.12.16.774598

**Authors:** Lidiia Koludarova, Rafaela Owusu, Irena Hlushchuk, Vilja Huovinen, Geoffray Montteuuis, Nyakuoy Yak, Ilya Belevich, Kah Ying Ng, Juhana H. Juutila, Eija Jokitalo, Merja Joensuu, Christopher B. Jackson, Tuula A. Nyman, Mikko Airavaara, Arafath K. Najumudeen, Brendan J. Battersby

## Abstract

Mitochondrial metabolism sets the pace of cortical neuron development in humans and mice. Here, we investigated the role of protein synthesis on mitochondrial ribosomes in this metabolic maturation programme. We found that mitochondrial protein synthesis drives a progressive remodelling of the organelle inner membrane ultrastructure for cristae biogenesis which determines the cellular metabolic profile and proteome early in cortical neuron development independently of mitochondrial respiration. Once mature, cortical neurons demonstrated an unexpected resilience to the inhibition of mitochondrial protein synthesis. Together, our findings identify mitochondrial protein synthesis as a key regulator for driving the organelle compartmentalisation and metabolism needed early for the development of cortical neurons.

## Introduction

Neurons receive, process, and transmit information through electrical and chemical signals to coordinate Metazoan physiology and behaviour. To facilitate this function, neurons obtain a highly polarized cell morphology during development with the growth of extensive branching processes that lead to cell-to-cell contacts. These connections between cells form synapses that are the cellular architecture that underpins functional circuits for the transmission of information. Following the activation of a genetic program to commit to a neuronal fate, mammalian cortical neuronal progenitor cells proceed to develop independently of the surrounding niche (*1–3*). The timing of this program ranges from weeks in rodents to years in primates and mitochondrial metabolism has been shown to set the tempo of this maturation program (*3*).

Mitochondria are cellular organelles that act as an integrated metabolic and signalling hub of the cell (*4*). The organelle is unique in that it contains a small multi-copy maternally inherited genome that encodes 13 hydrophobic protein subunits that are the core of four oxidative phosphorylation (OXPHOS) complexes (*5*). As a consequence, mitochondria compartmentalize all of the steps of gene expression within the organelle to synthesize this small subset of essential proteins. In turn, these proteins are assembled into modules with over 80 individual nuclear encoded OXPHOS structural proteins that eventually come together as large macromolecular membrane complexes through dedicated assembly pathways. Therefore, mitochondrial metabolism requires coordinated protein synthesis on cytosolic and mitochondrial ribosomes (*6*). As neurons develop a highly polarized cellular morphology, mitochondria migrate from the soma into the extensive branching neurite network but eventually become relatively stationary as the cell matures at intracellular regions with a high metabolic demand (*3*, *7–12*). This organelle positioning can therefore impose a spatial constraint for the continued assembly of OXPHOS complexes, requiring the transport of cytosolic ribosomes over large intracellular distances.

Mitochondrial OXPHOS complexes are localized within the inner membrane invaginations of the organelle known as cristae (*13*) and shape the structure of the membrane (*14*, *15*). The inherent demand for aerobic energy metabolism in a given cell determines stoichiometry of the OXPHOS complexes and which correlates with cristae number and size. However, it is well established that during development many distinct cell types are noted for the paucity of these mitochondrial inner membrane folds. This includes oocytes (*16–19*), stem cells (*20*) and neuronal progenitors (*3*). To supply the metabolic demand required for neuronal function (*21*), therefore, requires mitochondria to undergo cristae biogenesis during development. The mechanisms that coordinate the invagination of the inner membrane in cristae biogenesis, however, remain poorly understood and restricted to factors that largely govern the membrane shape (*22*).

Here, we addressed how mitochondrial protein synthesis regulates cristae biogenesis and the metabolic rewiring needed to develop a cortical neuron. We identified an early developmental window following the fate commitment of neuronal progenitors during which mitochondrial protein synthesis shapes the neuronal proteome, and gamma-aminobutyric acid (GABA) and glutamate metabolism required for neurotransmission. Surprisingly, this metabolic requirement was independent of mitochondrial respiration and was needed before the cristae were completely formed. In contrast, mature neurons displayed an inherent resilience to the inhibition of mitochondrial protein synthesis, potentially due to the slow turnover of assembled OXPHOS complexes in the membrane. Together, our findings establish mitochondrial protein synthesis as a key regulator in establishing an early phase of the cellular maturation program that drives cortical neuron development.

## Results

### Cortical neuronal development is associated with mitochondrial cristae biogenesis

To investigate the role of mitochondrial protein synthesis in cortical neuronal development, we used the *in vitro* culture of primary mouse cortical neurons isolated at embryonic day 15 (E15) from outbred mice (*23*) (Fig. 1A). This developmental stage is characterized by active neurogenesis prior to glial cells differentiation (*24*). To prevent glial cell expansion in the culture, we supplemented the medium with cytosine arabinoside (Ara-C) (*25*). This established model has been used to study neuronal development, neurodegeneration and aging, in an experimentally tractable system that recapitulates *in vivo* observations (*23*).

**Figure 1.**
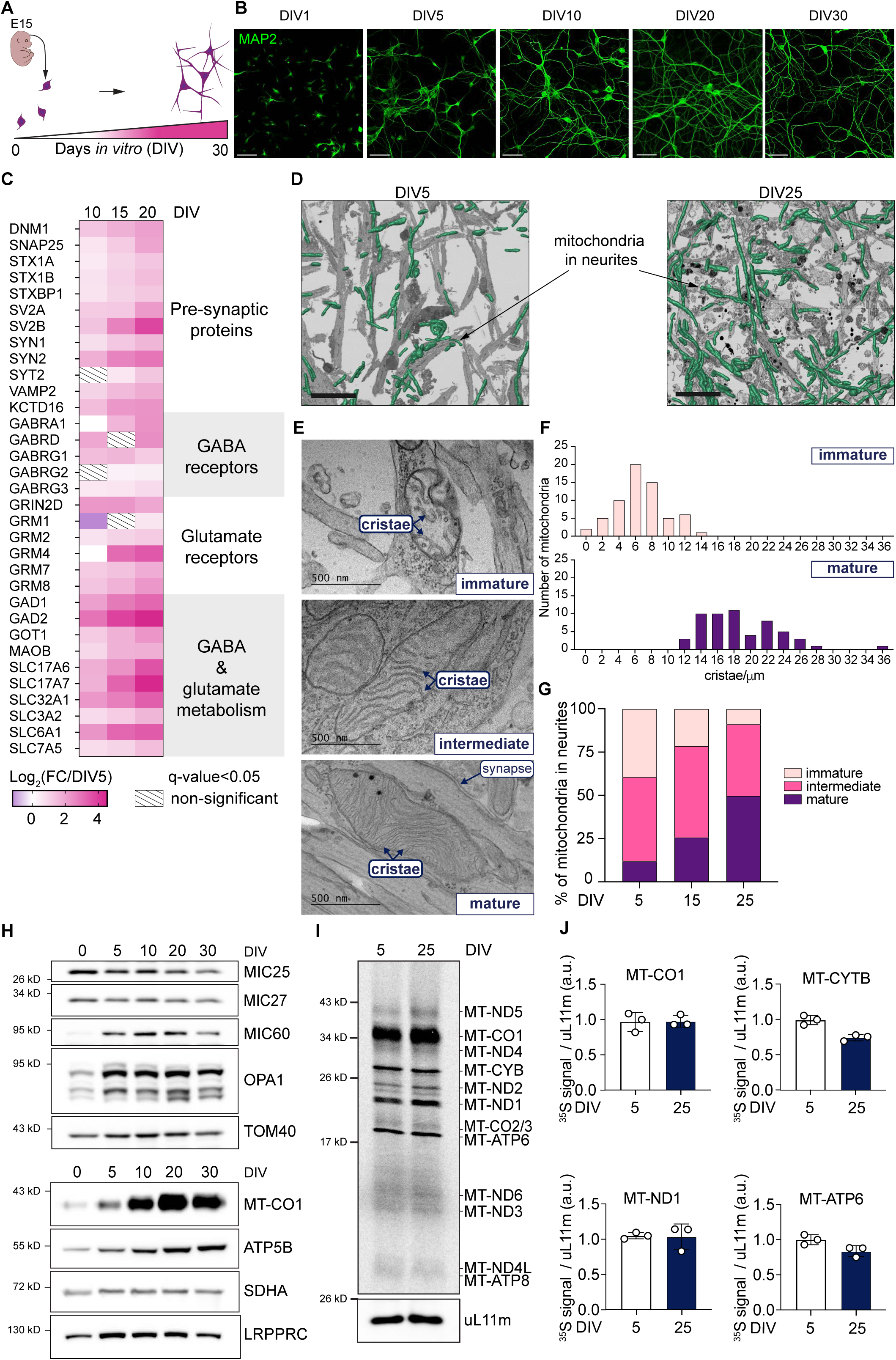
Mitochondrial cristae biogenesis during cortical neuronal development. **A.** Schematic of the experimental setup. **B.** Representative images of the neuronal networks at the indicated days *in vitro* (DIV) stained with the neuronal-specific microtubule-associated protein 2 (MAP2); scale bar 50 µm; **C.** Heatmap of the differential protein abundance in whole cell lysates of cortical neurons of selected neuronal proteins following quantitative label free LC-MS/MS. Data are from three independent cultures per time point and normalized to DIV5. **D.** Focused Ion Beam-Scanning Electron Microscopy (FIB-SEM) images of mitochondrial distribution (green) in neurites; scale bar 5 µm. **E.** Representative transmission electron microscopy (TEM) images of mitochondrial membrane ultrastructure in neurites. **F.** Histogram of cristae density in immature (n=64 mitochondria) and mature (n=56 mitochondria) quantified along the longitudinal axis of the organelle using micrographs obtained with TEM. **G.** Mitochondrial cristae density in neurites across developmental stages from three independent experimental cultures with 169-440 mitochondria scored per time point. **H.** Representative immunoblotting of whole cell lysates of cortical neurons. **I.** A representative ^35^S-metabolic pulse labelling of mitochondrial protein synthesis and immunoblotting for the mitochondrial ribosomal protein uL11m. **J.** Quantification of mitochondrial nascent chain synthesis for the indicated polypeptides from three independent biological cultures per time point with the data as a mean +/- SD.

During culture (DIV, days *in vitro*), the neuronal progenitors differentiate into mature neurons which was characterised by the extensive growth of the neurite network (Fig. 1B) and a switch in the transcriptional program of the cell (fig. S1). Using quantitative label free LC-MS/MS, we showed that this differentiation program was accompanied by a remodelling of the cellular proteome needed for neuronal function, including synaptic proteins, enzymes and solute carriers required for glutamate and GABA metabolism (Fig. 1C and fig. S2A-B). These metabolites are the primary neurotransmitters of these cortical neurons. As the neurite density increased, we observed a higher mitochondrial occupancy using 3D Focused Ion Beam-Scanning Electron Microscopy (FIB-SEM) modelling (Fig. 1D). Together, our data indicated that the cells progressively differentiated into a cortical neuronal phenotype.

Mitochondrial cristae biogenesis allows the surface area of the inner membrane of the organelle to increase without changing the organellar volume. During neuronal development, we observed remodelling of the mitochondrial inner membrane for cristae biogenesis. The cristae structure transitioned from membrane invaginations that were short and sparse to one that is elongated and densely packed (Fig. 1 E-G). Traditionally, the understanding of mitochondrial cristae biogenesis is largely defined by the phospholipid cardiolipin (*26*, *27*) and three protein complexes that structurally shape the membrane: mitochondrial contact site and cristae organizing system (MICOS) (*28*, *29*); the dynamin-related GTPase OPA1 (*30*, *31*); and the F_1_F_O_ -ATP synthase (Complex V) (*32–35*). We did not observe any stoichiometric increase in the protein abundance of MICOS subunits and OPA1 from DIV5 to 30 during which there is extensive cristae biogenesis (Fig. 1E-H). Hence, we hypothesized that the rate limiting component to cristae biogenesis would be the synthesis of the OXPHOS complexes as cargo to fill the membrane.

Indeed, we observed a robust progressive accumulation of MT-CO1 which is encoded in mitochondrial DNA (mtDNA) and synthesised by mitochondrial ribosomes within the organelle. MT-CO1 forms the catalytic core of Complex IV (*36*) and the increase in protein abundance occurred in tandem with cristae biogenesis during neuronal maturation (Fig. 1H and fig. S2C). All of the subunit components of the respiratory supercomplexes (*15*), encoded by both the mitochondrial and nuclear genomes, increased in abundance with cristae biogenesis (Fig. 1H and fig. S2C-D). In contrast, succinate dehydrogenase (Complex II), which is exclusively nuclear encoded and not a component of the mammalian respiratory supercomplexes (*15*), remained unchanged in abundance (e.g. SDHA) during cristae biogenesis and neuronal maturation (Fig. 1H).

Next, we investigated whether protein synthesis on mitochondrial ribosomes was developmentally regulated during cristae biogenesis. We found robust constant protein synthesis between DIV5 and DIV25 (Fig. 1I-J) and no alteration in the abundance of mitochondrial ribosomes and the associated nascent chain quality control factors (fig. S2). This suggests that there is no regulatory mechanism to adjust mitochondrial protein synthesis with respect to cristae maturation and OXPHOS abundance. Collectively, our data indicate that mitochondria undergo ultrastructural remodelling of the inner membrane to form cristae *de novo* in a process driven by the need to assemble the mitochondrial OXPHOS complexes to meet the metabolic demands of the developing neuron.

### Cytosolic protein synthesis regulation during cristae biogenesis

Next, we turned to the regulation of cytosolic protein synthesis during neuronal development and mitochondrial cristae biogenesis. In mature neurons, there is a progressive decline in cytosolic ribosomes and protein synthesis (*37*). Ribosomes are structurally remodelled (*38*) and less abundant in neurites compared to the soma with mRNA translation more active on monosomes than polysomes (*39*, *40*). It has been proposed that the physical spatial constraints of a neurite limit polysomes, favouring translation via monosomes instead (*37*, *39*). Given that total mRNA abundance does not strictly correlate with protein synthesis or protein abundance (*41–43*), we combined polysome profiling with RNA sequencing (*39*) and differential expression analysis (*44*) to analyse the translational status of individual mRNAs on monosomes vs. polysomes (Fig. 2A-B). In our analysis, we focused on two distinct stages of neuronal development and cristae biogenesis: DIV5 and 25 (Fig. 1).

**Figure 2.**
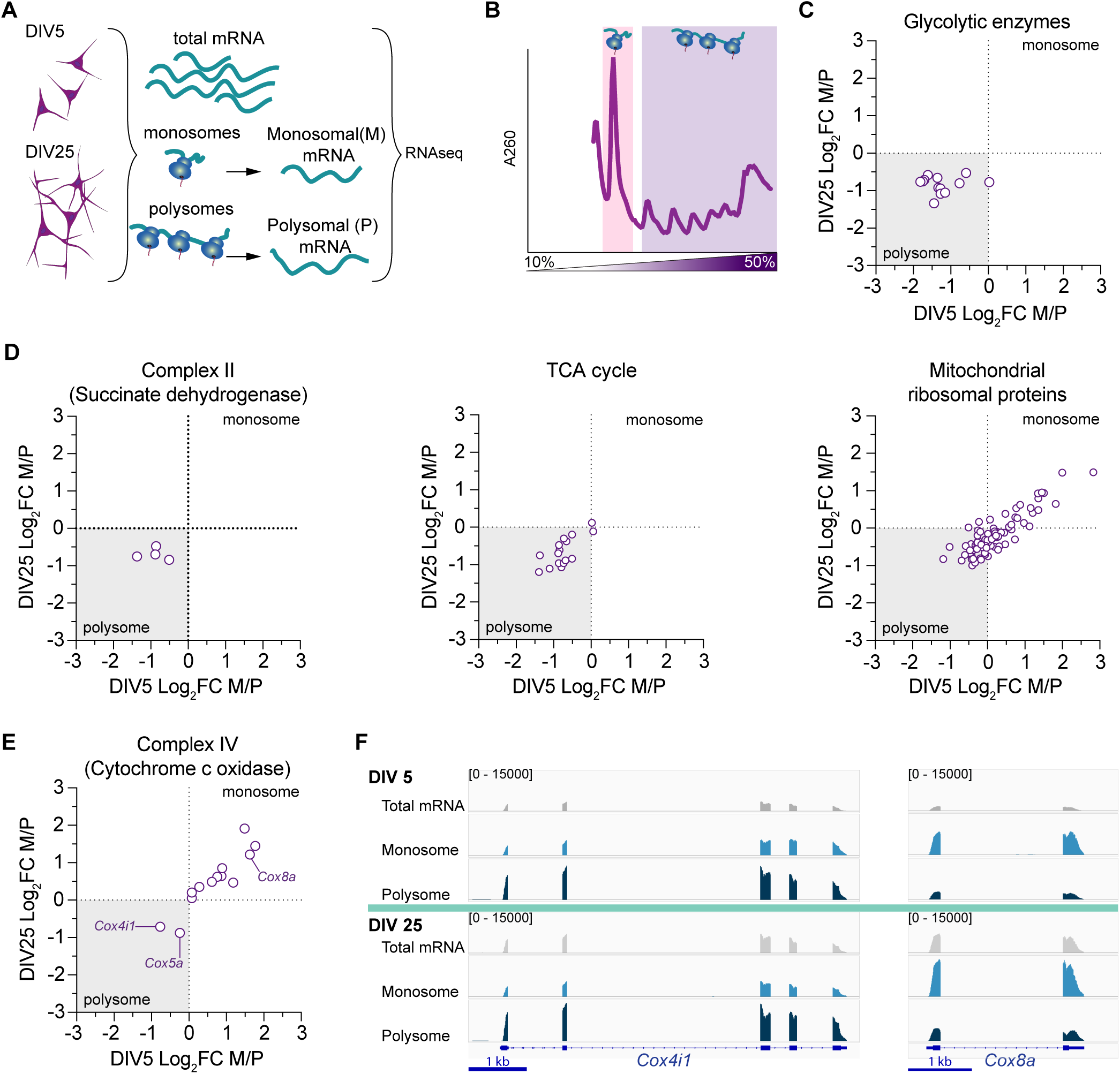
Regulation of cytosolic protein synthesis for mitochondrial cristae biogenesis. **A.** Schematic of the experimental workflow. **B.** Representative sucrose gradient fractionation analysis with A_260_ trace profile of a whole cell neuronal lysate following 5 days *in vitro* (DIV). **C to E.** Correlation plot of Log_2_ monosomes/polysomes (M/P) fold changes of nuclear-encoded transcripts between DIV5 (x-axis) and DIV25 (y-axis) using RNAseq and DESeq2 analysis. Data are from three independent biological cultures. **F.** Genome browser views of the footprint coverage of two Complex IV transcripts from total cellular mRNA, monosomes and polysomes during cortical neuron development. The y-axis indicates the number of reads.

First, we analysed the translation profile for glycolytic enzymes, which are known to be spatially enriched in the soma (*45*). These transcripts were preferentially enriched on polysomes consistent with their localisation within the soma and which did not change during neuronal development (Fig. 2C). In contrast, the translation profiles for transcripts encoding proteins destined for mitochondria reveal distinct differences that could reflect a layer of translation control in gene expression with the metabolic maturation of the organelle in the soma vs. neurites (Fig. 2D-E).

All of the central enzymes of the TCA cycle were found enriched on polysomes as were the subunits of Complex II (Fig. 2D). Complex IV transcripts, however, were enriched predominantly on monosomes, which could reflect the need to synthesize these subunits as mitochondria migrate throughout the neurite network concomitant with cristae biogenesis. The exception were *Cox4i1* and *Cox5a* (Fig. 2E-F). Both transcripts encode structural subunits that are part of the first assembly module with MT-CO1 to assemble Complex IV (*36*). Notably, there was no attenuation of cytosolic protein synthesis for Complex IV transcripts on either monosomes or polysomes as the mitochondrial cristae density increased during neuronal development (Fig. 1G and 2E-F). This differential translation regulation of Complex IV transcripts could reflect the stepwise need for subunits during assembly of the complex as mitochondria migrate out of the soma.

### Mitochondrial protein synthesis drives temporal remodelling of the cellular proteome and metabolism early in neuronal development

Due to the temporal relationship between cristae biogenesis and cortical neuron development (Figs. 1 and 3A), we asked whether protein synthesis on mitochondrial ribosomes contributed directly to neuronal maturation. The evolutionary origin of mitochondria from an alpha-proteobacteria renders mitochondrial protein synthesis sensitive to a broad range of antibiotics that inhibit bacterial protein synthesis (*46*). This includes chloramphenicol, which blocks mitochondrial translation elongation (*47*) and therefore the synthesis of the 13-mtDNA encoded OXPHOS proteins. As a consequence, chloramphenicol impairs cristae biogenesis (*48*).

**Figure 3.**
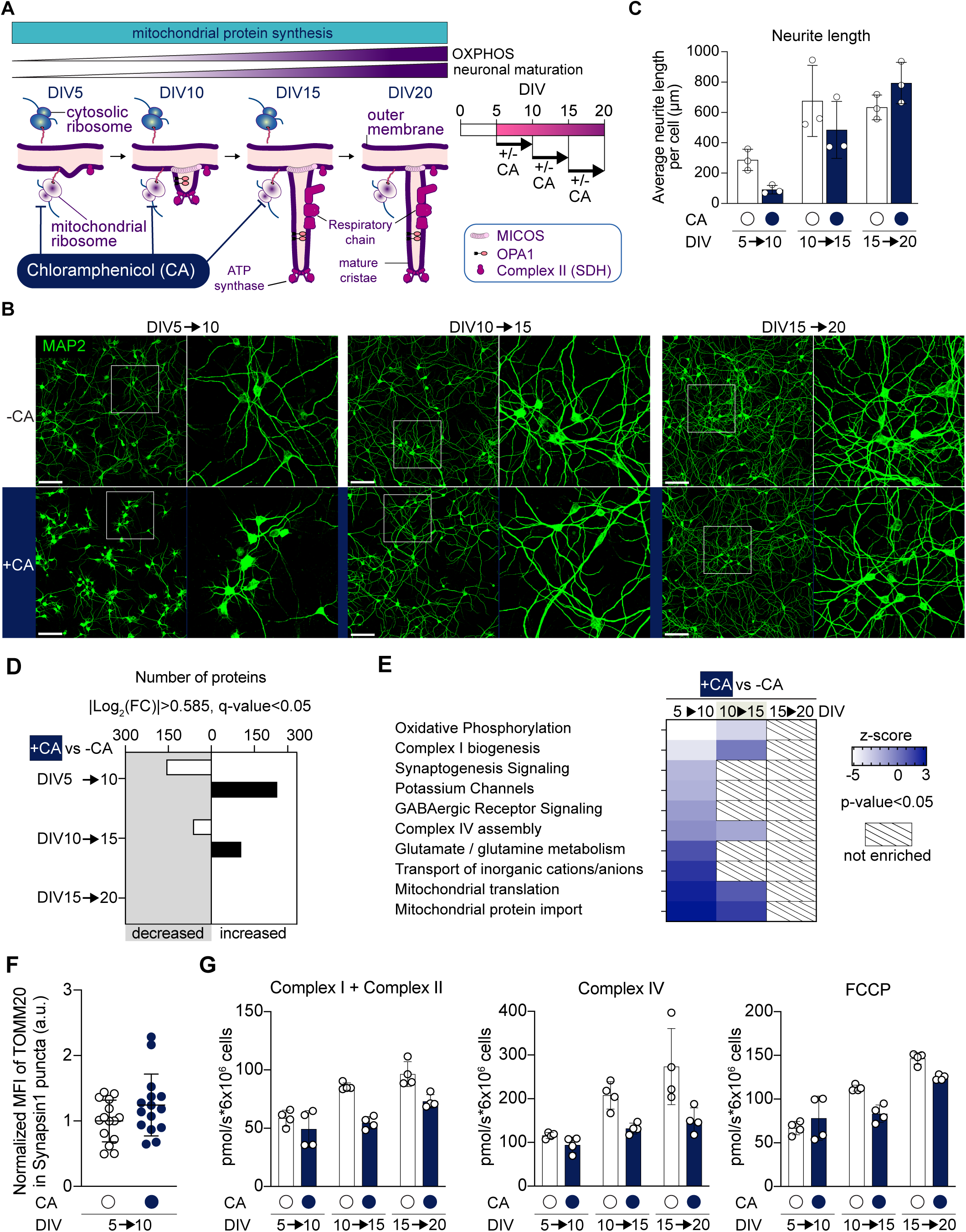
A regulatory role of mitochondrial protein synthesis in driving the early cellular development of cortical neurons. **A.** A schematic of the link between mitochondrial protein synthesis, cristae biogenesis and neuronal development and the experimental strategy for testing the mechanism with a sliding 5-day window treatment of chloramphenicol (CA). **B.** Representative images of the neuronal network at the indicated developmental periods of cells cultured for 5 days with or without chloramphenicol stained with the neuronal-specific microtubule-associated protein 2 (MAP2); scale bar 50 µm. **C.** Quantification of the average length of neurites per cell from a minimum of 40 cells per data point from three independent biological cultures; mean +/- SD**. D.** Total number of proteins with a differential abundance following analysis with label free quantitative LC-MS/MS of whole cell lysates from cultured neurons. Data are from three independent biological cultures per experimental condition. **E.** Heatmap of significantly enriched functional pathways (Ingenuity canonical pathways) of quantitative label-free LC-MS/MS data in D from cortical neurons cultured for 5 days with or without chloramphenicol during the indicated time intervals. **F.** Quantitative analysis of mitochondrial localization to presynaptic sites using TOMM20 as a mitochondrial marker and synapsin1 as a marker for presynaptic terminals. MFI, mean fluorescent intensity. Data are a mean +/- SD. **G**. Oxygen consumption analysis during cortical neuron development with or without a 5-day chloramphenicol treatment. The data represent complex I+II-linked respiration, complex IV respiration and FCCP-stimulated respiration. Data are a mean +/- SD from four independent biological cultures.

We used a successive sliding 5-day treatment window of chloramphenicol inhibition of mitochondrial protein synthesis to test the link between cristae biogenesis and cortical neuron development (Fig. 3A-B). This approach identified a period early in neuronal development between DIV5 and 10 whereby mitochondrial protein synthesis drives neurite outgrowth and remodelling of the cellular proteome (Figs. 3A-E and fig. S4A-B). By contract, mature neurons demonstrated a remarkable resiliency to chloramphenicol treatment (Figs. 3A-E and fig. S4A-B).

We further probed this dependency between mitochondrial protein synthesis and early cortical neuron development. The co-localization of the mitochondrial outer membrane protein TOMM20 to synapsin-1 at pre-synaptic terminals was unaffected by chloramphenicol (Fig. 3F), suggesting mitochondrial migration throughout the cellular network proceeded independently of protein synthesis. Likewise, organelle redox balance was unaffected by chloramphenicol (fig. S4D). However functionally, chloramphenicol impaired synaptic vesicle release following a high potassium induced depolarization (fig. S4E).

Mitochondrial respiration is a key determinant in the later maturation program of cortical neurons (*3*). However, the relative immaturity of mitochondrial cristae and the low stoichiometric abundance of the OXPHOS complexes from DIV5 to 10 (Fig. 1E-H and fig. S2C-D) would inherently limit the respiratory capacity of the organelle. To test this, we used high resolution respirometry to measure mitochondrial respiratory capacity during neuronal development. As expected (*3*), the respiratory activity of Complexes I, II, and IV, and maximal respiration progressively increased as the cristae formed and the neurons matured (Figs. 1E-G and 3G). To our surprise though, chloramphenicol had no effect on the mitochondrial respiratory capacity between DIV5 to 10 (Fig.3G) even though there is a severe reduction in the abundance of MT-CO1 (Fig. 4A-B). These findings suggests that the regulatory role of mitochondrial protein synthesis in early cortical neuron developmental program is independent of establishing the respiratory potential of the organelle.

**Figure 4.**
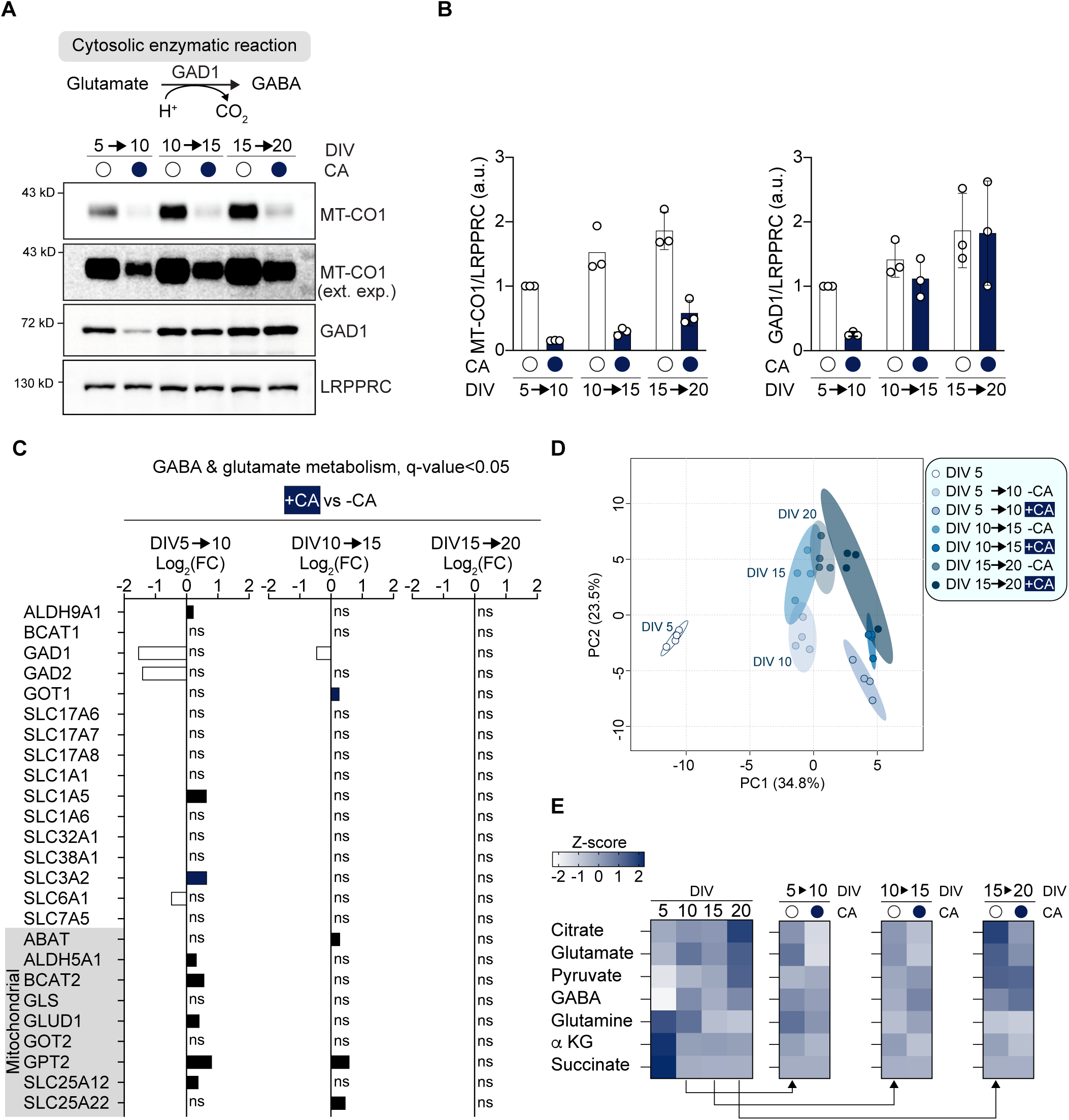
Mitochondrial protein synthesis regulates glutamate and GABA metabolism early in cortical neuron development. **A.** Representative immunoblotting of whole cell lysates of cortical neurons cultured with or without chloramphenicol (CA) for 5 days at the indicated developmental periods. **B.** Quantification of immunoblotting data of whole cell lysates in A. The data are a mean +/- SD from three independent biological cultures and treatments. **C.** Differential protein abundance of selected proteins involved in glutamate and GABA metabolism using quantitative label free LC-MS/MS of whole cell lysates. The data are from three independent biological cultures with a q-value < 0.05; ns, non-significant. **D.** Principal component analysis of the metabolome of cortical neurons during development and also following treatment with chloramphenicol for 5 days during the indicated time intervals. Data are from four independent biological cultures and treatments. **E.** Heat map of targeted metabolomics for selected metabolites from whole neurons at the indicated developmental time points and following treatment with chloramphenicol for 5 days during the indicated time intervals. Data are from four independent biological cultures and treatments.

### Mitochondrial protein synthesis regulates GABA/glutamate metabolism during early cortical neuron development

Cortical neuron cultures comprise predominantly of excitatory glutamatergic and inhibitory GABAergic neurons. Although glutamate and GABA are established neurotransmitters for cortical neurons, both metabolites can also serve as signalling molecules that guide growing neurons during development (*49–51*). A pathway analysis of our quantitative proteomic data indicated that GABA and glutamate metabolism was significantly affected between DIV5 and 10 with the inhibition of mitochondrial protein synthesis (Fig. 3E). The pathways regulating GABA and glutamate metabolism have cytosolic and mitochondrial branches. Our data indicated that the temporal regulation of mitochondrial protein synthesis affected only two cytosolic enzymes involved in GABA synthesis: GAD1 and GAD2; decarboxylases that convert glutamate into GABA (Fig. 4A-C). This regulatory mechanism on the protein abundance of these enzymes was lost once the neurons have more cristae and the neurons are mature (Fig. 4A-C).

Neuronal differentiation is characterized by a progressive metabolic rewiring of the cell towards a greater reliance on mitochondrial oxidation of glycolytic end products to fuel the TCA cycle and OXPHOS, and on fatty acid metabolism (*3*, *8*). To probe this further, we performed targeted metabolomic profiling. The biggest shift in the metabolome of the cell during neuronal development occurred between DIV 5 to 10 (Fig. 4D). This can be seen for example with the robust reduction in α-ketoglutarate (Fig.4E), a critical TCA cycle metabolite associated with cell fate, stem cell pluripotency, cell proliferation and epigenetic regulation (*52*, *53*). Following DIV10, the metabolic transition was more modest (Fig. 4D). In contrast, glutamate and GABA progressively increased in cellular abundance during neuronal development (Fig. 4E). However, chloramphenicol prevented this increase between DIV5 to 10 (Fig. 4E), but had no effect on the developmentally regulated reduction in α-ketoglutarate (Fig. 4E). These findings point to a regulatory role of mitochondrial protein synthesis in neurotransmitter metabolism during early neuronal maturation.

Next, we used a reverse genetic approach to disrupt mitochondrial protein synthesis (*54*, *55*). Overexpression of a catalytic mutant of the mitochondrial ribosome quality control factor MTRFR or the wild type TACO1 translation regulator by adeno-associated virus (AAV9) impaired mitochondrial protein synthesis (fig. S5). Both constructs reduced the abundance of MT-CO1 and GAD1 although not to the same extent as the complete inhibition of protein synthesis with chloramphenicol (fig. S5). These data provide complementary genetic evidence that mitochondrial protein synthesis *per se* contributes to the regulation of GAD1 abundance during early neuronal development.

## Discussion

Mitochondrial metabolism has recently emerged as an important determinant of the developmental trajectory of cortical neuron (*3*). Here, we explored the regulatory role that mitochondrial protein synthesis contributes in connecting cristae biogenesis to the metabolism of this cellular program. By combining the experimental tractability of *in vitro* neuronal development with pharmacological and genetic approaches, we identified an early window whereby the process of mitochondrial protein synthesis itself drives the cellular regulation of metabolism and the proteome needed for neurons to mature. This mechanism was active before cristae biogenesis was completed and prior to achieving the full respiratory capacity of the organelle. Together, our findings establish mitochondrial protein synthesis as a key regulator in shaping the neuronal proteome and glutamate and GABA metabolism needed for neuronal maturation and function.

An unexpected finding was the relative resiliency of mature neurons to the inhibition of mitochondrial protein synthesis. An analogous result has been observed before in genetically modified mouse models in which components of the mtDNA replication machinery (e.g. *Tfam* and *Twinkle*) were conditionally deleted in cortical neurons. In these models, the animals were clinically asymptomatic until 7 months of age (*56*, *57*). Notably, the CamKIIa promoter used to induce *Cre* in those studies occurred from postnatal day 21 onwards when cortical neurons are already mature (*3*, *58*). Thus, one possible explanation for the asymptomatic phenotypes could be a relatively slow turnover rate of the OXPHOS complexes, which would preserve the respiratory capacity needed for neuronal transmission for months. Indeed, the half-lives of these membrane protein subunits in primary neurons and brain tissue is on the order of weeks compared to days for the mitochondrial mRNA binding protein LRPPC ,(*59*). Thus, a slower turnover of fully assembled OXPHOS complexes is a key factor in the cellular susceptibility to mitochondrial protein synthesis dysfunction from antibiotics and the expression of pathogenic variants.

This then raises the question: why do mitochondrial gene expression disorders that impinge upon the nervous system exhibit such heterogeneity in terms of age of onset and severity if mature neurons can withstand the inhibition of mitochondrial protein synthesis? Several molecular and cellular parameters may be contributing factors. First, the developmental time scale to maturity of an individual neuronal lineage. Second, the rate at which mitochondrial cristae biogenesis and respiratory capacity are established across neuronal lineages. Third, the intracellular spatial positioning of mitochondria relative to compartmentalized biochemical pathways, such as glycolysis(*45*) and neurotransmitter metabolism, and organelle contacts such as with the endoplasmic reticulum. And lastly, since there is no physical barrier within mitochondria to separate the individual steps in gene expression, co-translational errors arising from aberrations in protein synthesis impinge upon the inner membrane and are fundamentally distinct from the complete inhibition of protein synthesis. Understanding how mitochondrial protein synthesis drives the cellular and metabolic maturation across terminally differentiated cell lineages is a critical step for the elucidation of mitochondrial diseases and identifying therapeutic targets.

## Materials and methods

### Animals and ethics

Wild-type NMRI outbred mice were obtained from Charles River and housed at the University of Helsinki under European legislation for animal use in research (license # KEK24-013, University of Helsinki). Mice were housed under a 12-hour light–dark cycle with food and water access *ad libitum*. All experiments were performed using primary embryonic cortical neuron cultures derived from pregnant wild-type NMRI mice unless indicated otherwise.

C57BL/6J mice (Jackson Laboratory, strain no. 000664, RRID: IMSR_JAX:000664) were maintained at the Queensland Brain Institute. All experimental procedures using animals were conducted under the guidelines of the Australian Code of Practice for the Care and Use of Animals for Scientific purposes and were approved by The University of Queensland (UQ), Molecular Biosciences Animal Ethics Committee (MBS AEC) (license # 2022/AE000770). Mice were housed in a PC2 facility under a 12-hour light–dark cycle with food and water access *ad libitum*.

### Primary embryonic cortical neuron cultures and treatment

Pregnant NMRI mice were euthanized via CO_2_ and cervical dislocation for the collection of E15 mouse embryos. Cortices from embryos were dissected as previously described(*60*), then pooled to isolate primary neurons. Briefly, dissected cortices were collected in a standard 15 mL canonical tube, washed three times with Hank’s balanced salt solution (HBSS) without Ca2+ or Mg2+ (Gibco, 14175-053), incubated on ice for 10 minutes and semi-digested with trypsin (MP Biomedicals, 103139) for 15 minutes at 37 °C. To isolate individual cells, trituration was done once with HBSS with 10% fetal bovine serum (FBS; Gibco, 10500056) and DNAse I (Roche, 11284932001), then twice more with only HBSS with 10% FBS. Cells were centrifuged at 100 x *g* for 1 minute, resuspended, and centrifuged again at 25 x *g* for 30 seconds in culture medium. The supernatant was collected for centrifugation at 100 x *g* for 2 minutes then resuspended in medium.

Isolated cortical neurons were cultured in neuronal maintenance medium containing neurobasal medium (Gibco, 21103049),1X B27 Supplement (Gibco, 17504-044), 1X Glutamax (Gibco, 35050-038), 100 µg/mL Primocin (Invitrogen, ant-pm-1), and 50 μg/mL uridine (Sigma, U3003). Cells were plated on pre-coated (0.01% poly-L-lysine; Bio-Techne Cultrex, 3438-100-01) with a density 2.08x10^5^ cells/cm^2^ then kept at 5% CO2, 37 °C. A quarter of the medium was changed every 1-2 days until sample collection. All cultures were supplemented with 3 µM Ara-C (Fisher Scientific, AC449560010) from DIV3 onwards. For the experiments with the inhibition of mitochondrial protein synthesis, neurons were treated with 124 µM chloramphenicol (Sigma-Aldrich, C3175), for 5 days at different time periods: DIV5 – DIV10, DIV10 – DIV15, DIV15 – DIV20. After administration of chloramphenicol on the first day of the treatment, a quarter of the medium was changed every 1-2 days with fresh medium supplemented with chloramphenicol.

Cortical neurons isolated from C57BL/6J mice were used for imaging analysis for vGlut1-pHluorin-mCherry, mitochondrial localization and MitoTracker Red CM-H_2_Xros. Pregnant C57BL/6J mice were euthanized via CO_2_ and cervical dislocation to collect E15 embryos. Isolated cortices from E15 embryos were combined, cultured and transfected as previously described(*61*). Briefly, dissected cortices were collected in Hanks′ Balanced Salt solution (HBSS, Sigma-Aldrich, Cat.no. H9269), digested with 2.5% trypsin (Gibco, Cat.no. 15090046) at 37 °C for 10 minutes, 1% DNAse I (Sigma-Aldrich, Cat.no. D5025) for 10 minutes at 37 °C, concurrently trypsin was deactivated using 100% heat-inactivated horse serum (Gibco, Cat.no. 26050070). Tissues were homogenized, then centrifuged at 120 x *g* for 8 minutes at room temperature. The pellets were then resuspended in serum-free Neurobasal medium (Gibco, Cat.no. 21103049) supplemented with 1X GlutaMAX (Gibco, Cat. no. 35050061), 10% heat-inactivated fetal bovine serum (FBS; Gibco, Cat.no. A5670701) and 1% penicillin-streptomycin (P/S 100 U mL^−1^ and 100 μg mL^−1^, respectively; Gibco, Cat.no. 15140122). Neurons were seeded at 100,000 cells per 78.54 mm² on glass-bottomed dishes (CellVis, Cat.no. D29-10-1.5-N), precoated with 1 mg mL^−1^ poly-L-lysine hydrobromide (PLL; Sigma-Aldrich, Cat.no. P2636) in 0.1 M Borate buffer (0.1M Boric acid (Sigma-Aldrich, Cat.no. B6768), 25 mM Sodium tetraborate (Sigma-Aldrich, Cat.no. 221732), and 75 mM Sodium Chloride (CSA Scientific, Cat.no. SA046) in Milli-Q water (pH 8.4)) overnight at 37 °C and washed three times with Ultrapure water (Invitrogen, Cat.no. 10977015). After 4-6 hours from plating, the medium was replaced with Neurobasal medium containing 1X GlutaMAX, 1% P/S, 1X B27 (Gibco, Cat.no. 17504044), and 50 mg mL^−1^ Uridine (Sigma-Aldrich, Cat.no. U3003). Hereinafter, one-quarter of the medium was renewed every 1-2 days. To generate neuronal cultures, 3 µM Ara-C (Sigma-Aldrich, Cat.no. C1768) was added from DIV 3 onwards. Cortical neurons were maintained at 37 °C in a humidified incubator with 5% CO_2_. Cultured cortical neurons were treated on DIV 5 with 124 µM Chloramphenicol (CA; Sigma-Aldrich, Cat. no. C3175), or PBS (vehicle control; Gibco, Cat.no. 10010023) with media changed daily for 5 days (DIV 5-10), prior to fixing and/or imaging. Where applicable, treated cortical neurons were transiently transfected with vGlut1-pHluorin-mCherry on DIV 8 using Lipofectamine 2000 (Invitrogen, Cat.no. 11668019) as per manufacturer’s instructions.

### Immunoblotting

Neurons grown on 6-well plates were collected in ice-cold phosphate-buffered saline (PBS) and pelleted. Pellets were stored at –80°C freezer until analyzed. Pellets were kept on ice and lysed in PBS containing 1% dodecyl-maltoside (DDM) (Thermo Scientific, 329370050), 1X complete protease inhibitor (Thermo Fisher Pierce, A32955) and 1 mM phenylmethylsulfonyl fluoride (PMSF) (Sigma, 93482). Protein concentrations were determined by Bradford assay (BioRad, 500-0006). Equal amounts of protein were resolved by tris-glycine SDS–polyacrylamide gel electrophoresis (SDS-PAGE) and subsequently transferred to nitrocellulose membrane using semidry transfer system. Membranes were blocked by a 1% skimmed milk in tris-buffered saline with 0.1% Tween 20 (TBST) at room temperature for 1 hour. This was followed by an overnight incubation at +4°C with primary antibodies in TBST with 5% bovine serum albumin (BSA). Detection was performed the next day using secondary horseradish peroxidase conjugates (Jackson ImmunoResearch). with the Radiance/Radiance Plus chemiluminescent substrate (Azure Biosystems, AC2204/AC2103) and Azure c300 chemiluminescent imaging system (Azure Biosystems, AZI300-01). Linear signal adjustments to brightness were applied using Azure c300 software. Representative images were subsequently cropped in Adobe Illustrator.

### Immunofluorescent microscopy

For microscopy experiments, cortical neurons were plated on glass coverslips (thickness #1.5) at a density 1.65x10^5^ cells/cm^2^). Glass coverslips were pre-coated with 1mg/mL poly-L-lysine hydrobromide (Sigma, P2636). Neurons were plated in neuronal culture medium containing 1X neurobasal medium, 1X Glutamax supplement, 100 µg/mL Primocin, 50 μg/mL uridine and 20% neuroglial conditioned medium prepared as described before(*61*). A quarter of the medium was exchanged every other day with neuronal maintenance medium until sample collection. All cultures were supplemented with 3 µM Ara-C from DIV3 onwards (Fisher Scientific, AC449560010).

To collect the samples, medium was aspirated, and cells were fixed with 4% paraformaldehyde (PFA) for 15 minutes at room temperature. After PFA removal, coverslips were washed three times with PBS and permeabilized using 0.1% Triton x-100 in PBS for 10 minutes followed by three washes with PBS. Coverslips were blocked in 5% BSA in PBS containing 0.1% Tween 20 (PBST) for 1 hour at room temperature. Primary antibodies were prepared in 5% BSA in TBST, added to the coverslips and incubated overnight in the dark at 4 °C. The following day, after three washes with PBST, coverslips were incubated with fluorescent dye conjugated secondary antibody for 1 hour at room temperature followed by three final PBST washes. Coverslips were mounted with ProLong™ Glass Antifade Mountant (Thermo Fisher, P36982) on microscopy slides and incubated overnight at 4 °C in the dark before imaging. Imaging was performed using Olympus FV4000 confocal microscope with UPLXAPO 20x/0.80 objective (WD 0.6 mm) and CellSens FV imaging software. Brightness adjustments, per image soma count and neurite length analysis were performed in Fiji, image processing package of ImageJ.

For mitochondrial localization analysis, E15 cortical neurons were cultured on 96-well plates (Corning®, Cat.no. 3603), treated with 124 µM Chloramphenicol or PBS as described above, then fixed at DIV 10 and DIV 20 with 4% paraformaldehyde (Electron Microscopy Sciences, Cat. no. 15710) in PBS for 30 minutes at room temperature. Cells were then washed three times in 0.5% BSA in PBS (BSA/PBS 5 minutes each), permeabilized with 0.05% Triton X-100 for 5 minutes, and then blocked with 1% BSA/PBS for 30 minutes at room temperature. Primary mouse anti-synapsin 1 (Synaptic Systems, Cat. no. 106011) and rabbit anti-TOMM20 (Abcam, Cat. no. ab186734) antibodies were diluted in 1% BSA/PBS (1:1,000) and incubated overnight at 4 °C. The following day, samples were washed thrice with 1% BSA/PBS (5 minutes each) and incubated for 1 hour at room temperature with secondary antibodies in 1% BSA/PBS (1:1,000): Alexa Fluor 488-conjugated Goat anti-mouse IgG (H + L; Invitrogen, Cat. no. A32723; 1:1,000 dilution) and Alexa Fluor 546-Goat anti-Rabbit IgG (H + L; Invitrogen, Cat. no. A11035; 1:1,000 dilution), and nuclei were stained with DAPI (Sigma-Aldrich, Cat. no. D9542). Image acquisition was performed using a Zeiss C-Achroplan ×32/0.85 NA water immersion objective lens with a correction collar (M27, UV-VIS-IR; Carl Zeiss) on a confocal/two-photon laser-scanning microscope (LSM 980 NLO Airyscan 2, Carl Zeiss) built around an Axio Observer 7 body and equipped with an Airyscan 2 super-resolution detector, a 34-channel spectral photomultiplier tube (PMT) array, two internal GaAsP PMTs, a transmission PMT and two external GaAsP PMTs for non-descanned detection in two-photon microscopy, and controlled by Zen Blue software. Images were acquired randomly. Pearson’s colocalization coefficient and mean fluorescent intensity (MFI) analysis were conducted using CellProfiler v4.2.8 (Broad Institute, Inc.).

### Live-cell imaging and analysis

Cortical neurons from E15 C57BL/6J embryos were seeded on 96-well plates coated with 1 mg mL^−1^ PLL at cell densities of 60,000 cells per well. High-content mitochondrial assessments were done as previously described(*62*). Briefly, ROS production was measured with 400 nM MitoTracker Red CM-H_2_Xros (Invitrogen, Cat. no. M7513) staining for 40 minutes with 20 µM Menadione crystalline as a positive control (Merck, Cat. no. M5625) for 20 minutes. Neurons were then rinsed and counterstained with Hoechst 33342 (1:10,000) for 5 minutes, rinsed again, transferred to BrainPhys™ Imaging Optimized Medium (Stemcell Technologies, Cat. no. 05796) 5 minutes prior to imaging. All incubations and washes were performed at 35 °C. Cells were imaged using ×40/0.75 HNA air objective on Operetta CLS high-content analysis system (Revvity/PerkinElmer). Unbiased automatic imaging (60 fields/well) and quantification were completed using Harmony software (v4.9) as previously described(*62*). Briefly, nuclei identified using Hoechst, and neuronal soma regions were defined by subtracting nuclear areas from total cell-body areas, restricting cytoplasmic regions of interest to perinuclear space. Border-touching, irregular and non-viable cells were excluded. Mitochondrial puncta along neuronal processes were identified using spot-detection algorithms with ∼200,000–400,000 cells acquired per well in a 96-well plate with the Find Spots algorithm identifying ∼400,000–700,000 puncta per well. Size, shape and fluorescence intensity (per-pixel average) of selected objects were measured. Individual puncta intensities were normalized to the background intensity (corrected intensity = spot maximum / spot background).

### Fluorescence imaging of vGlut1-pHluorin

To monitor synaptic vesicle recycling, we utilized the pH-sensitive green fluorescent protein pHluorin and mCherry fused with vesicular glutamate transporter 1 (vGlut1-pH-mCherry), a kind gift from Professor Victor Anggono, Queensland Brain Institute, University of Queensland, Australia(*63*, *64*). The construct works as a sensor for synaptic vesicle exocytosis and endocytosis: vGlut1-pH-mCherry fluorescence is quenched in the acidic vesicle lumen and rapidly dequenched following fusion with the plasma membrane(*63*, *64*). In short, cortical neurons from E15 C57BL/6J embryos were seeded on glass-bottom dishes coated with 1 mg mL^−1^ PLL at cell densities of 60,000 cells per well. Neurons transiently expressing with vGlut1-pHluorin-mCherry were treated with 124 µM Chloramphenicol or PBS for 5 days and transferred to Low K^+^ imaging buffer 5min prior to imaging.

The green fluorescence intensity of the reporter vGlut1-pHluorin-mCherry was then recorded in each region of interest at basal (Low K^+^) level, followed by stimulation using High K^+^ imaging buffer. The regions of interest were chosen randomly. For resting and stimulated conditions, neurons were imaged in Low K⁺ buffer consisting of 0.5 mM MgCl_2_ (Chem-Supply, Cat. no. MA029), 2.2 mM CaCl_2_ (Sigma-Aldrich, Cat. no. C5080), 5.6 mM KCl (Ajax Finechem, Cat. no. 1206119), 145 mM NaCl (Amresco, Cat. no. X190), 5.6 mM D-glucose (Amresco, Cat. no. 0188), 0.5 mM ascorbic acid (Sigma-Aldrich, Cat. no. A5960), 0.1% BSA (Sigma-Aldrich, Cat. no. A7638), 15 mM HEPES (Gibco, Cat. no. 15630-080) at pH 7.4 and 290–310 mOsm. High K⁺ buffer is the same as Low K^+^ except for 56 mM KCl and 95 mM NaCl. All imaging was performed at 37 °C, and 5% CO_2_.

Time-lapse movies, 100 frames (Low K^+^) and 5,000 frames (High K^+^), were acquired at 50 Hz using a Roper Scientific Ring-TIRF microscope equipped with an iLas2 double-laser illuminator (Roper Scientific), a Nikon CFI Apo TIRF ×100/1.49-NA oil-immersion objective (Nikon Instruments) and a Perfect Focus System (Nikon Instruments). Imaging was performed using two Evolve512 delta EMCCD cameras (Photometrics) mounted on a TwinCam LS Image Splitter (Cairn Research), a quadruple beam splitter (ZT405/488/561/647rpc, Chroma Technology) and a QUAD emission filter (ZET405/488/561/640 m, Chroma Technology) and Metamorph software (MetaMorph Microscopy Automation and Image Analysis Software, v7.7.8; Molecular Devices) as described previously(*65*). Imaging was done on regions of interests that contained neurons expressing vGlut1-pHluorin-mCherry. The 594-nm laser was used to locate transfected neurons, and the 488-nm laser was used simultaneously to record changes in fluorescence following High K^+^ stimulation. Equal-sized regions of nerve terminals were identified based on axonal location and round morphology and the pHluorin fluorescence elicited by High K^+^ stimulation over time using the Time Series Analyzer plugin in ImageJ2/Fiji2 software (National Institutes of Health, v1.54p) was then quantified to analyse activity-dependent changes in fluorescence (Δ*F/F*_0_), which were normalized to the peak fluorescence elicited by the stimulation as previously described(*64*).

### Electron microscopy

For all electron microscopy experiments, cortical neurons were plated on glass coverslips with #1 thickness in at a density 1.65*10^5^ cells/cm^2^. For ultrastructural analysis using transmission electron microscopy, the neurons were fixed in 2% glutaraldehyde (Sigma-Aldrich) in 0.1M sodium cacodylate buffer (pH 7.4), and flat embedded as described earlier(*66*). Briefly, after 25 minutes fixation at room temperature, the cells were post-fixed with reduced 1% osmium tetroxide in cacodylate buffer for 1 hour at room temperature, gradually dehydrated in ethanol and acetone, and embedded into epoxy (TAAB812 resin). 60-nm-thick sections were cut parallel to the coverslip, picked-up on single slot copper grids, and post-stained with uranyl acetate and lead citrate. Images were acquired on a Jeol JEM-1400 transmission electron microscope operating at 80 kV using a Gatan Orius 1000B bottom-mounted CCD camera. For unbiased analysis at least 25 imaging areas were selected at low magnification across the sections containing neurites, and then images were acquired at the nearest mitochondria-containing neurite area at nominal magnification of 4000x (pixel size 1.6 nm). Representative images were acquired at nominal magnification of 15000x (pixel size 0.42 nm). For mitochondrial ultrastructure analysis, images from three independent cultures were pseudonymized and shuffled together for blind classification into three phenotypes (immature, intermediate, mature) without the knowledge of their DIV using Microscopy Image Browser (MIB)(*67*, *68*). Results of the blind classification were restored back to their corresponding DIV for evaluation. Mitochondria classified as “immature” (n=64) and “mature” (n=56) were used for the measurement of the cristae density using MIB. Cristae quantification was performed along the longest longitudinal axis of each mitochondrion by counting the number of cristae that intersected the axis.

Mitochondrial morphology in 3D was studied using focused ion beam scanning electron microscopy (FIB-SEM). The cells were fixed with 2% glutaraldehyde (Sigma-Aldrich) in 0.1M cacodylate buffer (pH 7.4) containing 2 mM CaCl_2_ for 30 min at room temperature and then washed three times for 3 minutes each in the same buffer. The fixed cells were flat-embedded for FIB-SEM using a modified version of the protocol of Boassa et al.(*69*) Both osmication steps were extended, the first to 1 hour and the second to 30 minutes. All washing steps were shortened to 1 minute, and the en-bloc staining with Walton’s lead aspartate was omitted. Cells were dehydrated in a graded ethanol series (50%, 70%, 96%, and twice in 100%; 1 minute each), briefly dipped into 100% acetone before embedding in Durcupan ACM resin (Sigma-Aldrich) prepared according to the manufacturer’s instructions. Resin infiltration was carried out in 50% Durcupan in acetone for 1 hour then in 100% Durcupan without component C for 2 hours, and then in 100% Durcupan with component C for 15 minutes. Finally, the cells were embedded in complete Durcupan between two glass slides separated by a 400 µm silicone spacer, left for 2 hours, and polymerized at 60 °C for at least 48 hours.

FIB-SEM datasets were acquired with Crossbeam 550 FIB-SEM (Carl Zeiss Microscopy, Oberkochen, Germany) using 1.6-kV beam voltage, 350-500 pA current, and 1 μs X 4 line average dwell time, producing datasets with 12 nm slicing and 6 × 6 nm pixels. Basic image processing (brightness and contrast adjustment, intensity normalization, and alignment) and the subsequent segmentation were performed in Microscopy Image Browser (MIB)(*67*, *68*). The generated models were exported and rendered in Amira (Thermo Fisher Scientific, Waltham, MA).

### Radioisotope labeling of mitochondrial nascent chains

Cortical neurons grown on 6 cm^2^ plates were pre-incubated in the labeling medium containing modified DMEM without methionine and cysteine (Sigma-Aldrich, D0422), 10% FBS, 1X Glutamax supplement, 50 μg/mL uridine for 25 minutes. Cytosolic protein synthesis was inhibited by addition of 100 mg/mL Anisomycin (Sigma, A9789) for 5 minutes. This was followed by a 45-minute pulse with 200 mCi/mL ^35^S Met-Cys (Revvyty, NEG772014MC) to label mitochondrial nascent chains. After 3 X 3-minute PBS washes, cells were collected and pelleted. Pellets were resuspended in PBS and treated with Benzonase nuclease (Millipore, E1014) according to a manufacturer’s instructions. Protein concentrations were determined with Bradford assay and equal protein amounts were resuspended in 1X translation loading buffer (186 mM Tris-Cl pH 6.7, 15% glycerol, 2% SDS, 0.5 mg/mL bromophenol blue, 6% beta-mercaptoethanol). From these samples, 20 μg of protein was aliquoted for immunoblotting to be used as a loading control for comparing mitochondrial protein synthesis rate between DIV5 and DIV25. Samples in translation loading buffer were loaded onto a 12-20% gradient tris-glycine SDS-PAGE to separate labelled nascent chains. Gels were dried and exposed to a phosphorimager screen. Screens were imaged using Azure Sapphire FL biomolecular imager (Azure Biosystems, IS4000). Following imaging, gel was rehydrated and stained with Coomassie-blue.

### Quantitative label-free proteomics

Mouse embryonic cortical neurons cultured in 6-well plates were collected in ice-cold PBS, pelleted, and stored at -80 °C until further analysis. Pellets were kept on ice and lysed in PBS containing 1% DDM, 1X complete protease inhibitor and 1 mM PMSF. Protein concentrations were determined by Bradford assay (BioRad). The proteins were precipitated on amine beads as previously described(*70*). The precipitated proteins on beads were dissolved in 50 mM ammonium bicarbonate, reduced, alkylated and digested with trypsin (1:50 enzyme:protein ratio; Promega, United States) at 37 °C overnight. The resulting peptide mixture was purified by STAGE-TIP method using a C18 resin disk (3M Empore).

Peptide samples were analyzed by a nanoElute UHPLC coupled to a timsTOF PRO2 mass spectrometer (Bruker Daltonics, Bremen, Germany) via a CaptiveSpray ion source. Peptides were separated on a 25 cm reversed phase C18 column (1.6µm bead size, 120Å pore size, 75µm inner diameter, Ion Optics) with a flow rate of 0.3 µL/min and a solvent gradient from 0-35% B in 60 minutes. Solvent B was 100% acetonitrile in 0.1% formic acid and solvent A 0.1% formic acid in water. The mass spectrometer was operated in DIA-PASEF mode. Mass spectra for MS were recorded between m/z 100 and 1700. Ion mobility resolution was set to 0.85–1.30 V·s/cm over a ramp time of 100 ms. The MS/MS mass range was limited to m/z 475-1000 and ion mobility resolution to 0.85-1.30 V s/cm to exclude singly changed ions. The estimated cycle time was 0.95 s with 8 cycles using DIA windows of 25 Da. Collisional energy was ramped from 20eV at 0.60 V s/cm to 59eV at 1.60 V s/cm.

Raw data files from LC-MS/MS analyses were submitted to DIA-NN (version 1.9.2) for protein identification and label-free quantification using an in silico generated library from mouse (UniProt 2024) and a contaminants database. Carbamidomethyl (C) was set as a fixed modification. Trypsin without proline restriction cleavage option was used, with one allowed miscleavage and peptide length range was set to 7-30 amino acids. MS1 and MS2 mass accuracy was set to 15ppm and 20 ppm and precursor false discovery rate (FDR) allowed was 0.01 (1%). Match between runs and RT-dependent cross-run normalization were activated. LC-MS/MS data quality evaluation and statistical analysis was done using software Perseus ver 1.6.15.0 and pathway analysis was done using Ingenuity Pathway Analysis (Qiagen).

### Polysome profiling

Cortical neurons from 6-8 X 10 cm^2^ plates per replicate were used for polysome profiling. Cells were pre-treated with 100 mg/mL Anisomycin for 5 minutes, placed on ice and harvested using ice-cold PBS containing 100 mg/mL Anisomycin. Collected pellets were stored at –80 °C until further analysis. Pellets were lysed in a polysome profiling lysis buffer containing 20 mM Tris-HCl pH 7.5, 150 mM NaCl, 5 mM MgCl_2_, 1 mM DTT, 100 μg/mL anisomycin, 1% Triton X-100) with Ribolock RNAse inhibitor (Thermo Scientific, EO0381) for 20 minutes and centrifuged for 5 minutes at 13,000 *x g* at +4°C. The lysate was loaded on a linear 10–50% sucrose gradient with 20 mM HEPES pH 7.6, 100 mM KCl, 5 mM MgCl_2_ and centrifuged in the Sorvall rotor TH641 (Thermo Scientific) for 3 hours at 35 000 rpm at 4 °C. Equal 650 μL fractions were collected from the top of the gradient. Monosomes and polysomes containing fractions were determined using automated BioComp Piston Gradient Fractionator with Triax three wavelength flow cell for UV (A260 and A280) following ultracentrifugation.

### RNA-sequencing

Total RNA was isolated from cortical neuron cultures at DIV5 and DIV25 using the ReliaPrep RNA Miniprep Kit (Promega, Z6010). From sucrose gradients, fractions corresponding to monosomes or polysomes the RNA was extracted using Trizol-Chlorophorm RNA extraction protocol. Following RNA isolation, samples were treated with DNase I treatment (NEB, M0303S) and purified with RNAClean XP magnetic beads (Beckman Coulter, A63987). Strand-specific, polyA-selected libraries with ERCC spike-ins were prepared and deep sequenced by Azenta Life Sciences on an Illumina NovaSeq 2 X 150-bp run, yielding 22–51 million reads per sample. Reads were trimmed with Trimmomatic v0.36 and aligned to the *Mus musculus* GRCm38 reference genome using STAR aligner v.2.5.2b. Differential expression between was analyzed using DESeq2 with the Wald test.

### Metabolomics analysis

Cortical neurons were grown in 12-well plates. At the indicated time points and conditions, the medium was collected and diluted 1:50 in ice-cold extraction buffer containing 80% acetonitrile in distilled water and centrifuged for 10 minutes at 4 °C, transferred to HPLC vials and stored at -80 °C prior to analysis. The remaining media was aspirated, cells were washed with ice-cold PBS, followed by an addition of the extraction buffer to cells. To extract metabolites the plates were place on a plate shaker at 70 rpm for 10 minutes at 4 °C. Collected extraction buffer containing metabolites was centrifuged, transferred to HPLC vials and stored at -80 °C prior to analysis.

Briefly, 5 µL of sample was injected into a Thermo Dionex UltiMate 3000 HPLC system (Thermo Scientific) coupled with a Q Exactive Plus Orbitrap mass spectrometer (Thermo Fisher Scientific). Samples were run in randomized order with quality control samples and blanks inserted every tenth injection. The HPLC was equipped with a hydrophilic ZIC-pHILIC column (150 X 2.1 mm, 5 μm) and a ZIC-pHILIC guard column (20 X 2.1 mm, 5 μm, Merck Sequant) for metabolite separation. Chromatographic separation was achieved using a gradient program with mobile phases comprising 200 mmol/L ammonium bicarbonate (pH 9.3, adjusted with 25% ammonium hydroxide), 100% acetonitrile, and deionized water. A linear solvent gradient was applied, decreasing the organic solvent from 80% to 35% over 16 minutes, at a flow rate of 0.15 mL/min and a column oven temperature of 45 °C. The ammonium bicarbonate solution was kept at 10% throughout the run, resulting in a constant concentration of 20 mmol/L.

A Q Exactive Plus Orbitrap mass spectrometer (Thermo Fisher Scientific) equipped with electrospray ionization was coupled to the HPLC system for metabolite profiling and identification. For metabolite profiling, polarity switching mode was employed with a resolution (RES) of 70,000 (at 200 m/z) to detect both positive (3,400 V) and negative (3,000 V) ions across a mass range of 75-1,000 m/z. Settings included a sheath gas of 28 arbitrary units (AU) and auxiliary gas of 8 AU; vaporizer temperature of 280 °C; and ion transfer tube temperature of 300 °C. The instrument was controlled using Xcalibur software version 4.1.31.9 (Thermo Scientific). Metabolite peaks were validated by comparison to commercial standards (Sigma-Aldrich). Data quality was assessed throughout the run using an in-house quality control cell line, processed as previously described(*71*). Raw data were analyzed using Skyline(*72*). Metabolites were normalized to protein concentration measured by the BCA assay (Bio-Rad). Compounds were identified by matching the mass and retention time of detected peaks to an in-house library generated from metabolite standards (mass tolerance of 5 ppm and retention time tolerance of 2 minutes).

### High-resolution oximetry

Oxygen consumption rates were determined using an Oroboros O2k as described before(*73*). Briefly, cells were collected and resuspended in respiration medium containing 0.5 mM EGTA, 3 mM magnesium chloride, 60 mM K-lactobionate, 20 mM taurine, 10 mM potassium dihydrogen phosphate, 20 mM HEPES, 110 mM sucrose and 1 g/L fatty acid-free BSA (pH 7.1). Following routine respiration assessment, cells were permeabilized by digitonin at a final concentration of 5 μg/mL. Substrates were added to stimulate specific electron transport pathways and measure the corresponding oxygen consumption (1mM Malate; 5mM Pyruvate; 5mM Glutamate in rapid succession, then 1.25 mM ADP, 10 µM cytochrome c and 10 mM succinate with the flux stabilizing between each substrate addition). Oligomycin (10 nM) was added to assess leak respiration. This was followed by titration (0.5 μM steps) of carbonylcyanide p-trifluoromethoxyphenyl-hydrazone (FCCP) to assess maximal uncoupled respiration. Measurement of the residual respiration was performed by adding rotenone (0.5 μM) and antimycin A (2.5 μM). Complex IV activity was obtained by addition of ascorbate (2 mM) and N,N,N,N-Tetramethyl-p-phenylenediaminedihydrochloride (TMPD) (0.5 mM), followed by azide (10 mM).

### AAV treatment

The cDNAs of the human *Mtrfr* GSQ catalytic mutant and the wild type mouse *Taco1* were cloned into the AAV9 vector pSubCAG-WRPE into the PmlI and MluI restrictions sites using restriction endonucleases PmlI (NEB, R0532S), MluI (NEB, R3198S) and T4 DNA ligase (NEB, #M0202). Cloning was verified by plasmid sequencing. AAV9s were produced by the AAV Gene Transfer and Cell Therapy core facility at the University of Helsinki. Viruses were administered with a medium change at DIV2 at indicated MOI. One-quarter of the culture medium was changed every 2 days until cells were harvested at DIV10.

## Antibodies

| **Name** | **Source** | **Cat. no.; RRID** | **Dilution** |
|---|---|---|---|
| APOOL (MIC27) | Sigma-Aldrich/Atlas Antibodies | HPA000612; AB_1078594 | IB 1:2,000 |
| ATP5B | Proteintech Group | 17247-1-AP; AB_2061878 | IB 1:5,000 |
| CHCHD6 (MIC25) | Proteintech Group | 20639-1-AP; AB_10697667 | IB 1:2,000 |
| GFP 3H9 | ChromoTek | F00036; AB_10773374 | IB:1:5,000 |
| GAD1 | Proteintech Group | 10408-1-AP; AB_2107733 | IB 1:4,000 |
| IMMT (MIC60) | Proteintech Group | 10179-1-AP; AB_2127193 | IB 1:2,000 |
| LRPPRC | Proteintech Group | 21175-1-AP; AB_10733879 | IB 1:8,000 |
| MAP2 | Sigma-Aldrich/CHEMICON | ab5622; AB_91939 | IF 1:2,000 |
| MT-CO1 | Abcam/Mitosciences | ab14705; AB_2084810 | IB 1:10,000 |
| MTRFR | BioGenes GmbH | Customized antibody(*54*) | IB 1:500 |
| mL11 | Proteintech Group | 15543-1-AP; AB_2297856 | IB 1:20,000 |
| OPA1 | BD | 612606; AB_399888 | IB 1:10,000 |
| PHB2 | Proteintech Group | 66424-1-Ig; AB_2811041 | IB 1:5,000 |
| SDHA | Abcam/Mitosciences | ab14715/C2061; AB_301433 | IB 1:10,000 |
| Synapsin 1 | Synaptic Systems | 106011; AB_2619772 | IF 1:1,000 |
| TACO1 | Proteintech Group | 21147-1-AP; AB_10732604 | IB:1:1,000 |
| TOMM20 | Abcam | ab186734; AB_2716623 | IF 1:1,000 |
| TOMM40 | Proteintech Group | 66658-1-Ig; AB_2882015 | IB 1:10,000 |
| Alexa 488 anti-mouse IgG | Thermo Fisher Scientific | A32723; AB_2633275 | IF 1:1,000 |
| Alexa 546 anti-rabbit IgG | Thermo Fisher Scientific | A11035; AB_143051 | IF 1:1,000 |
| Goat anti–mouse IgG | Jackson ImmunoResearch | 115-035-146; AB_2307392 | IB 1:10,000 |
| Goat anti–rabbit IgG | Jackson ImmunoResearch | 111-035-144; AB_2307391 | IB 1:20,000 |

IB – Immunoblotting; IF - Immunofluorescence

## Acknowledgements

The authors wish to acknowledge the technical assistance, facilities and support of the life science research infrastructures at HiLIFE, University of Helsinki: Electron Microscopy Unit (EMBI); Light Microscopy Unit (LMU); AAV Gene Transfer and Cell Therapy; Instruct-HiLIFE Biocomplex unit; and the Laboratory Animal Center Core Facility. Jenni Montonen and Liisa Konttinen from Division of Pharmacology and Pharmacotherapy, Faculty of Pharmacy, University of Helsinki for technical assistance. The mass spectrometry-based proteomic analyses were performed by the Proteomics Core Facility, Department of Immunology, University of Oslo/Oslo University Hospital, which is supported by the Core Facilities program of the South-Eastern Norway Regional Health Authority. This core facility is also a member of the National Network of Advanced Proteomics Infrastructure (NAPI). We would also like to thank the facilities and staff at Queensland Brain Institute’s Advanced Microscopy Facility at The University of Queensland (UQ) for the assistance with microscopy.

## Author contributions

Conceptualization: LK; BJB.

Data curation: LK; RO; VH; NY; GM; KYN; IB; TAN; CJ; MJ; AKN; BJB.

Formal analysis: LK; RO; NY; GM; IB; JJ; TAN; CJ; MJ; AKN; BJB.

Investigation: LK; RO; VH; NY; GM; KYN; CJ; MJ; TAN; AKN.

Methodology: LK; IH; NY; MA; MJ; BJB.

Project administration: LK; BJB.

Resources: IH; MA.

Software: LK; RO; IB; AKN.

Supervision: LK; MA; MJ; AKN; BJB.

Validation: LK; BJB.

Visualization: LK; RO; BJB.

Writing-original draft: LK; BJB.

Writing-review and editing: LK; IH; RO; VH; NY; GM; KYN; IB; TAN; EJ; CJ; MJ; AKN; MA; BJB.

---

**Supplementary figure 1.**
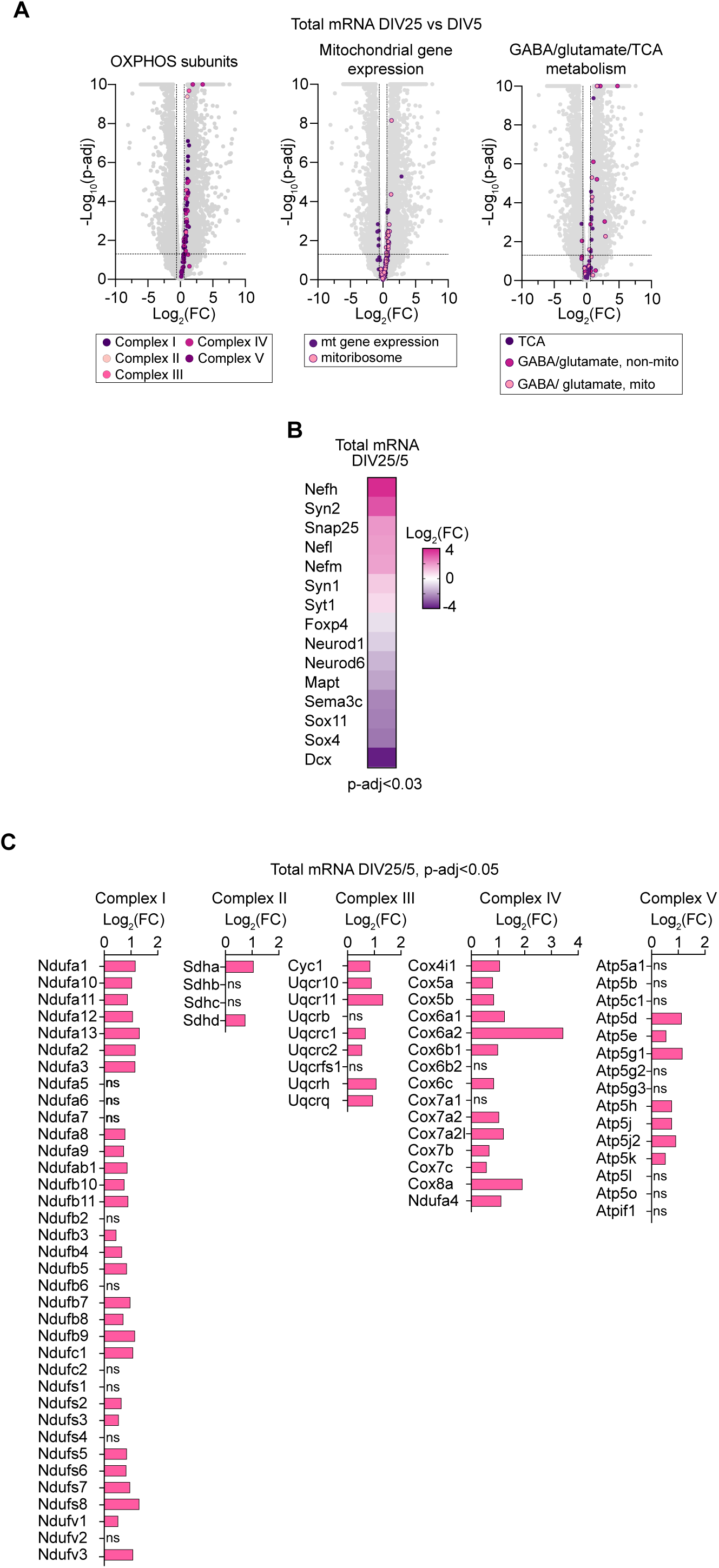
Transcriptional regulation during cortical neuronal development associated with OXPHOS synthesis for cristae biogenesis and metabolic rewiring. **A.** Volcano plots of differential transcript abundance at days *in vitro* (DIV) DIV25 vs DIV5 using strand-specific RNAseq with DESeq2 analysis. Data are from three independent biological cultures per developmental time point. The threshold for significance indicated by the dashed lines: Log_10_(q-value) > 1.3, Log_2_(FC) > 0.585 and Log_2_(FC) < -0.585. **B.** A heat map of the differential mRNA expression analysis of specific neurogenesis and differentiated neuronal markers determined by a strand-specific RNAseq and DESeq2, q-value <0.03. The data are from three independent biological cultures per developmental time point. **C.** Differential mRNA expression analysis of individual nuclear-encoded OXPHOS transcripts at DIV25 vs DIV5 using strand-specific RNAseq and DESeq2 analysis, q-value <0.05 (n=3 for each group as in A); ns, non-significant.

**Supplementary figure 2.**
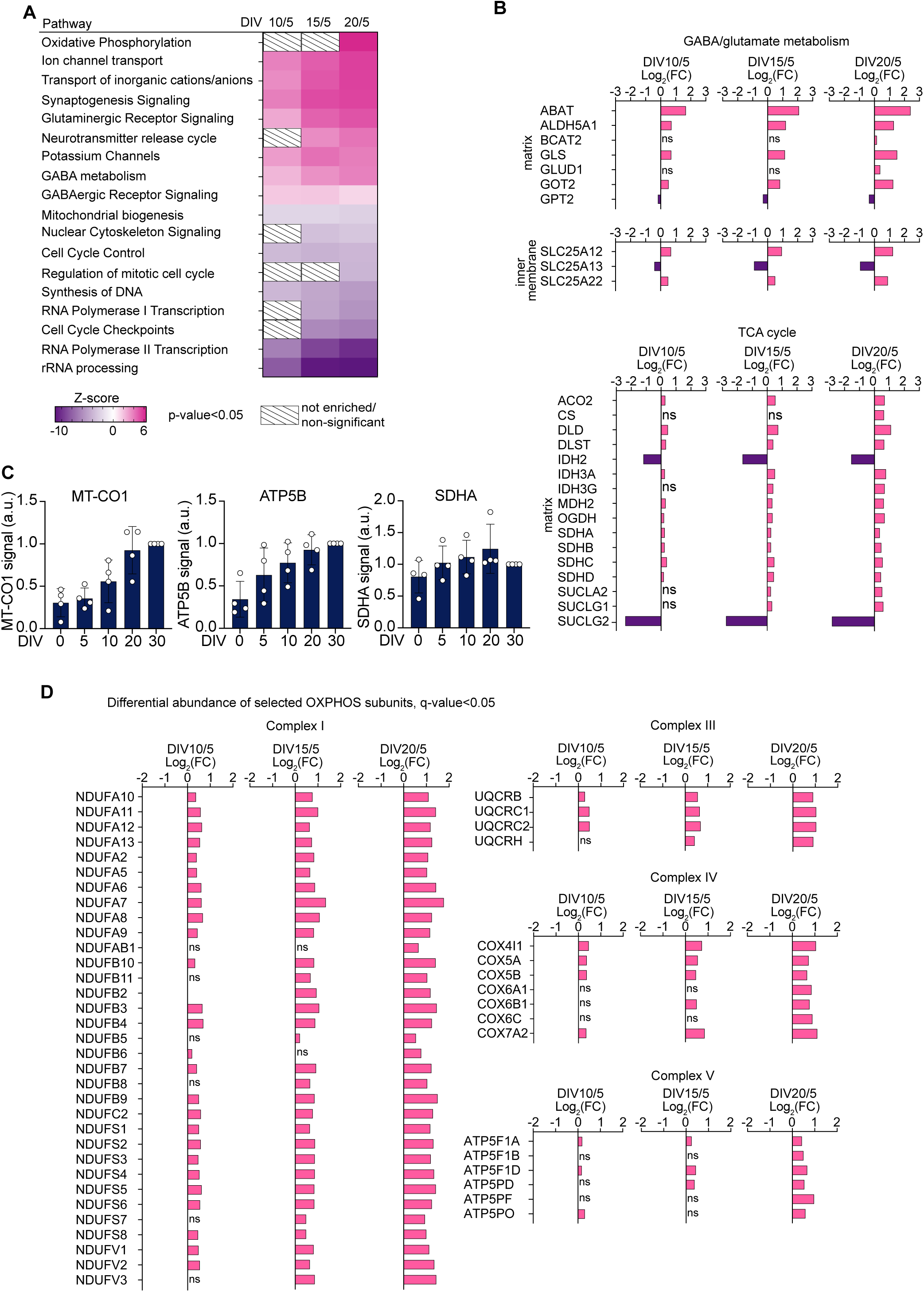
Proteome remodelling during cortical neuronal development associated with OXPHOS synthesis for cristae biogenesis and metabolic rewiring. **A.** Significantly enriched functional pathways (Ingenuity canonical pathways) of quantitative label-free LC-MS/MS from whole cell lysates of cortical neurons at the indicated days *in vitro* (DIV) relative to DIV5. **B.** Differential protein abundance of selected mitochondrial proteins determined by quantitative label free LC-MS/MS with a q-value < 0.05 from three independent biological cultures per developmental time point; ns, non-significant. **C.** Densitometric analysis of the immunoblotting signal of selected proteins from Fig.1.H. The data are a mean +/- SD normalized to the DIV30 signal from four independent biological experiments. **D.** Differential protein abundance of selected mitochondrial OXPHOS proteins determined by quantitative label free LC-MS/MS with a q-value < 0.05 from three independent biological cultures per developmental time point.

**Supplementary figure 3.**
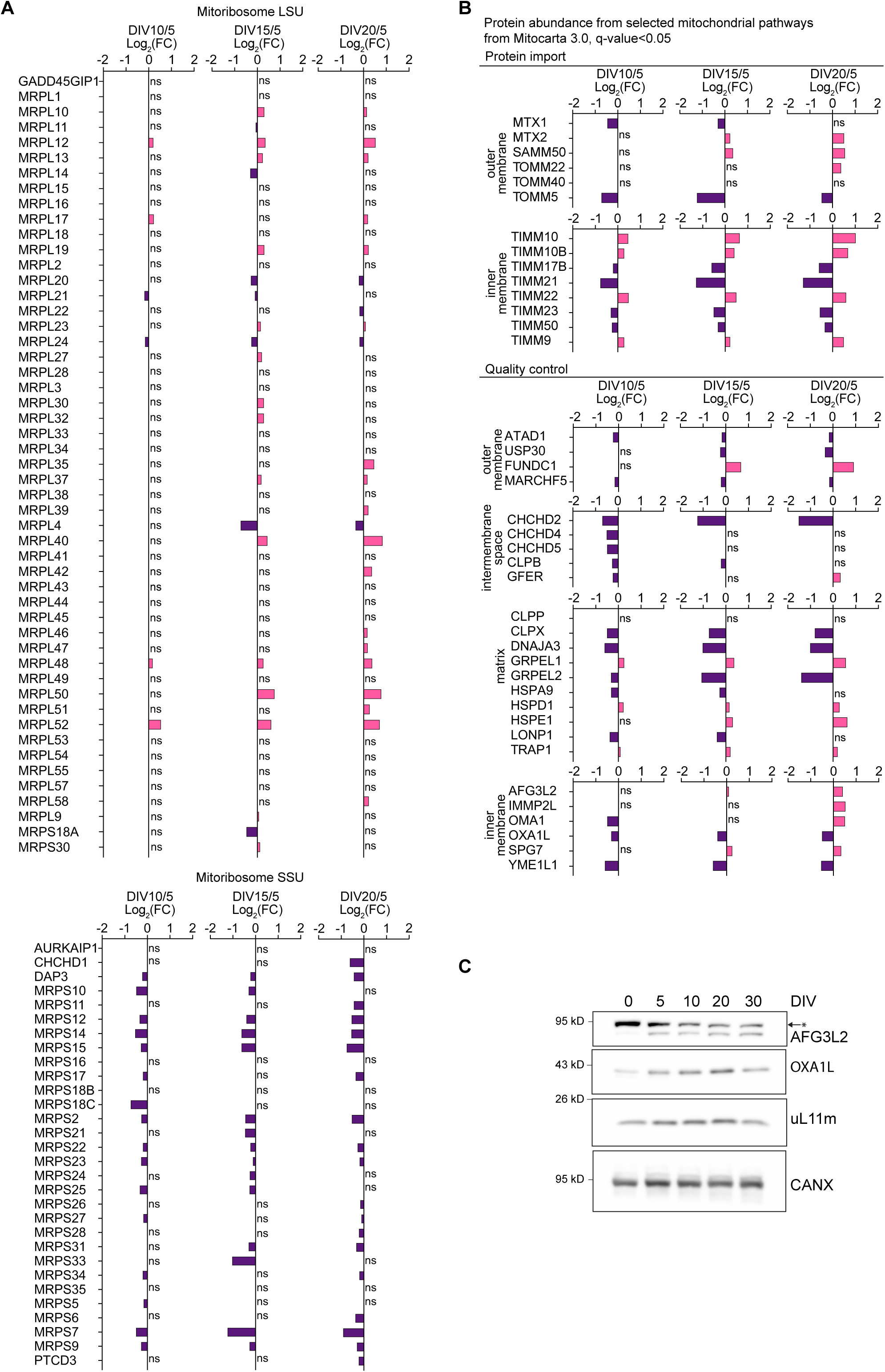
Proteomic analysis of selected mitochondrial proteins during cortical neuron development. A-B. Differential protein abundance of selected mitochondrial proteins determined by quantitative label free LC-MS/MS with a q-value < 0.05 from three independent biological cultures per developmental time point; ns, non-significant; days *in vitro* (DIV). **C.** Representative immunoblotting of whole cell lysates of cortical neurons.

**Supplementary figure 4.**
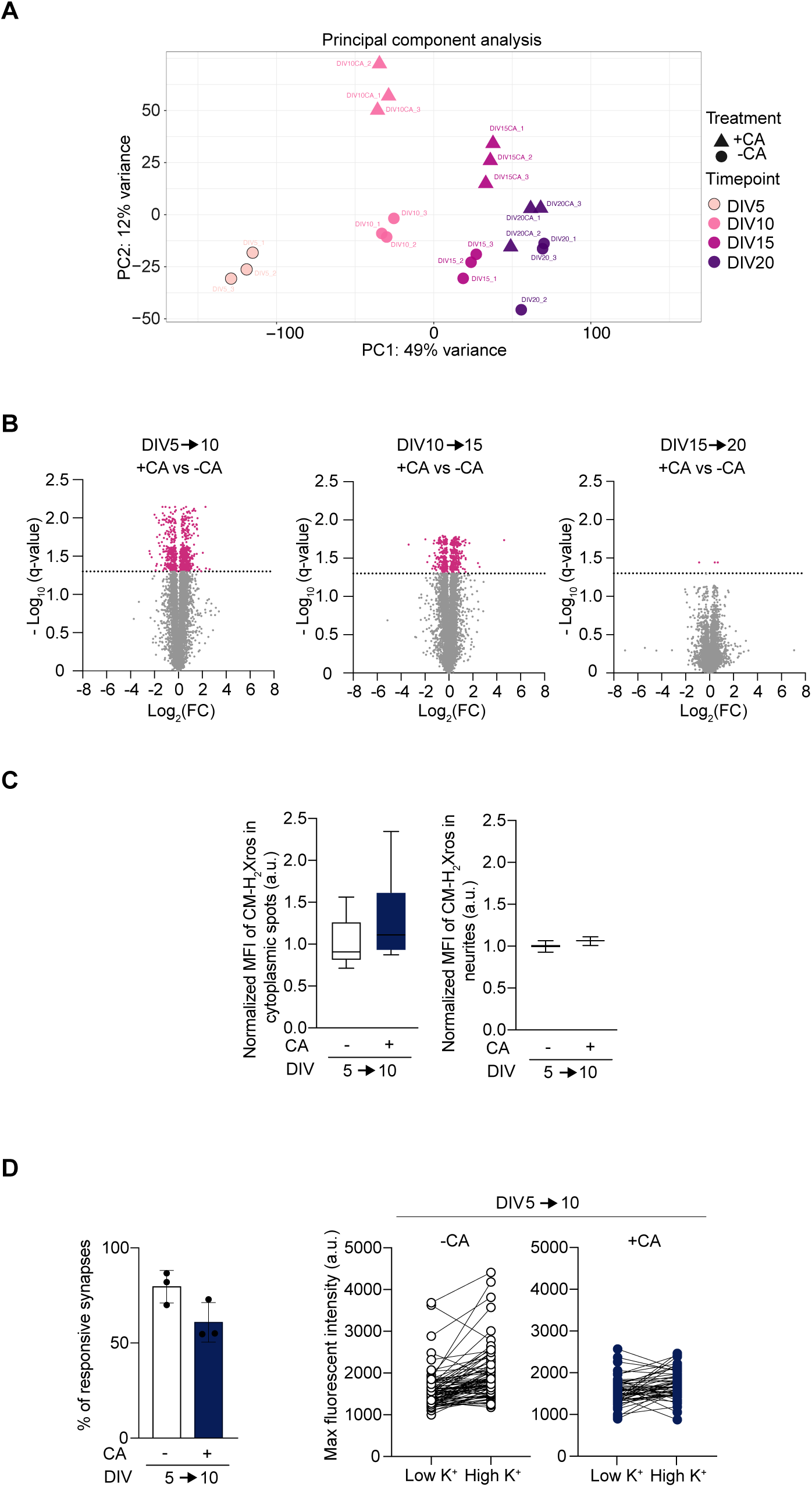
A regulatory role of mitochondrial protein synthesis in driving the early cellular development of cortical neurons. **A.** Principal component analysis of quantitative label free LC-MS/MS from whole cell lysates from cortical neurons cultured for 5 days with or without chloramphenicol (CA) during the indicated developmental time intervals. Data are from three independent biological cultures per developmental time point and treatment condition; days *in vitro* (DIV). **B.** Volcano plot of differential protein abundance determined by quantitative label-free LC-MS/MS of whole cell lysates from cortical neurons cultured for 5 days with or without chloramphenicol during the indicated time intervals. Data are from three independent biological cultures per developmental time point and treatment condition. The dashed line represents a significance threshold of q-value<0.05. **C.** vGlut1-pHluorin based monitoring of synaptic vesicle recycling in cortical neurons at DIV10 cultured with or without chloramphenicol for 5 days. Left, the number of the synapses responsive to stimulation with chemical depolarization. Data are a mean +/- SD, n=3. Right, the response of individual synapses to stimulation with chemical depolarization. **D.** Quantification of ROS production in cortical neuronal soma and neurites at DIV10 cultured with or without chloramphenicol for 5 days using Mitotracker Red CMH2XRos. Individual puncta intensities were normalized to the background intensity (corrected intensity = spot maximum / spot background).

**Supplemental figure 5.**
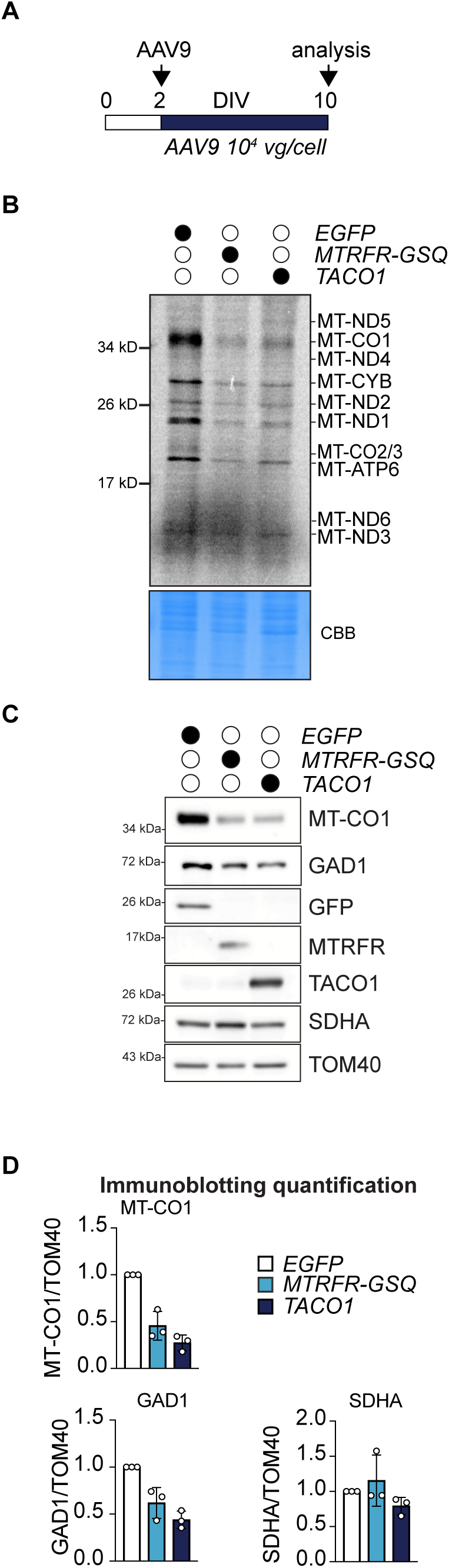
Genetic impairments to mitochondrial protein synthesis impinge upon GAD1 abundance. **A.** A schematic of AAV9 transduction of cortical neurons during development (days *in vitro*, DIV) for cDNA overexpression and sampling time point. **B.** ^35^S-metabolic pulse labelling of mitochondrial protein synthesis at the indicated AAV9 treatment conditions. Staining with Coomassie blue (CBB) for protein loading. **C.** Representative immunoblotting of whole cell lysates from cortical neuron cultures at DIV10 treated with an EGFP expressing virus as a control or the catalytic GSQ mutant of human *MTRFR* and mouse wild type *Taco1* cDNAs at 1×10^4^ viral genomes/cell (vg/cell). **D.** Densitometric analysis of the immunoblotting signal of selected proteins. Data are normalized to the TOM40 signal. Data are a mean +/- SD from three independent biological cultures.

## References

1. B. J. Molyneaux, P. Arlotta, J. R. L. Menezes, J. D. Macklis, Neuronal subtype specification in the cerebral cortex. Nat. Rev. Neurosci. 8, 427–437 (2007).

2. D. Linaro, B. Vermaercke, R. Iwata, A. Ramaswamy, B. Libé-Philippot, L. Boubakar, B. A. Davis, K. Wierda, K. Davie, S. Poovathingal, P.-A. Penttila, A. Bilheu, L. De Bruyne, D. Gall, K.-K. Conzelmann, V. Bonin, P. Vanderhaeghen, Xenotransplanted human cortical neurons reveal species-specific development and functional integration into mouse visual circuits. Neuron 104, 972–986.e6 (2019).

3. R. Iwata, P. Casimir, E. Erkol, L. Boubakar, M. Planque, I. M. Gallego López, M. Ditkowska, V. Gaspariunaite, S. Beckers, D. Remans, K. Vints, A. Vandekeere, S. Poovathingal, M. Bird, I. Vlaeminck, E. Creemers, K. Wierda, N. Corthout, P. Vermeersch, S. Carpentier, K. Davie, M. Mazzone, N. V. Gounko, S. Aerts, B. Ghesquière, S.-M. Fendt, P. Vanderhaeghen, Mitochondria metabolism sets the species-specific tempo of neuronal development. Science 379, eabn4705 (2023).

4. A. Suomalainen, J. Nunnari, Mitochondria at the crossroads of health and disease. Cell 187, 2601–2627 (2024).

5. S. Anderson, A. T. Bankier, B. G. Barrell, M. H. de Bruijn, A. R. Coulson, J. Drouin, I. C. Eperon, D. P. Nierlich, B. A. Roe, F. Sanger, P. H. Schreier, A. J. Smith, R. Staden, I. G. Young, Sequence and organization of the human mitochondrial genome. Nature 290, 457–465 (1981).

6. R. S. Isaac, E. McShane, L. S. Churchman, The multiple levels of mitonuclear coregulation. Annu. Rev. Genet. 52, 511–533 (2018).

7. V. Rangaraju, M. Lauterbach, E. M. Schuman, Spatially Stable Mitochondrial Compartments Fuel Local Translation during Plasticity. Cell 176, 73–84.e15 (2019).

8. S. H. Saber, N. Yak, X. L. H. Yong, Y. T. Bong, H. Leeson, C.-Y. Dai, T. Binder, S. Lu, R. Purushothaman, A.-S. Lenaerts, L. Almeida-Souza, L. Koludarova, S. Er, I. Hlushchuk, A. Gaudin, S. Singh, T. A. Nyman, J. R. Harmer, S. Zuryn, E. Wolvetang, G. H. Talbo, M. Airavaara, B. J. Battersby, A. J. van Waardenberg, V. Anggono, G. Balistreri, M. Joensuu, DDHD2 provides a flux of saturated fatty acids for neuronal energy and function. Nat. Metab. 7, 2117–2141 (2025).

9. F. Frigerio, M. Casimir, S. Carobbio, P. Maechler, Tissue specificity of mitochondrial glutamate pathways and the control of metabolic homeostasis. Biochim. Biophys. Acta 1777, 965–972 (2008).

10. W. Li, J. Li, J. Li, C. Wei, T. Laviv, M. Dong, J. Lin, M. Calubag, L. A. Colgan, K. Jin, B. Zhou, Y. Shen, H. Li, Y. Cui, Z. Gao, T. Li, H. Hu, R. Yasuda, H. Ma, Boosting neuronal activity-driven mitochondrial DNA transcription improves cognition in aged mice. Science 386, eadp6547 (2024).

11. T. L. Lewis Jr, G. F. Turi, S.-K. Kwon, A. Losonczy, F. Polleux, Progressive Decrease of Mitochondrial Motility during Maturation of Cortical Axons In Vitro and In Vivo. Curr. Biol. 26, 2602–2608 (2016).

12. M. C. Faits, C. Zhang, F. Soto, D. Kerschensteiner, Dendritic mitochondria reach stable positions during circuit development. Elife 5, e11583 (2016).

13. K. M. Davies, M. Strauss, B. Daum, J. H. Kief, H. D. Osiewacz, A. Rycovska, V. Zickermann, W. Kühlbrandt, Macromolecular organization of ATP synthase and complex I in whole mitochondria. Proc. Natl. Acad. Sci. U. S. A. 108, 14121–14126 (2011).

14. A. Mühleip, R. K. Flygaard, R. Baradaran, O. Haapanen, T. Gruhl, V. Tobiasson, A. Maréchal, V. Sharma, A. Amunts, Structural basis of mitochondrial membrane bending by the I-II-III2-IV2 supercomplex. Nature 615, 934–938 (2023).

15. W. Zheng, P. Chai, J. Zhu, K. Zhang, High-resolution in situ structures of mammalian respiratory supercomplexes. Nature 631, 232–239 (2024).

16. S. Wischnitzer, An electron microscope study of cytoplasmic organelle transformations in developing mouse oocytes. Wilhelm Roux Arch. Entwickl. Mech. Org. 166, 150–172 (1970).

17. D. Bahety, E. Böke, A. Rodríguez-Nuevo, Mitochondrial morphology, distribution and activity during oocyte development. Trends Endocrinol. Metab. 35, 902–917 (2024).

18. S. Stern, J. D. Biggers, E. Anderson, Mitochondria and early development of the mouse. J. Exp. Zool. 176, 179–191 (1971).

19. A. H. Sathananthan, A. O. Trounson, Mitochondrial morphology during preimplantational human embryogenesis. Hum. Reprod. 15 **Suppl 2**, 148–159 (2000).

20. A. Prigione, B. Fauler, R. Lurz, H. Lehrach, J. Adjaye, The senescence-related mitochondrial/oxidative stress pathway is repressed in human induced pluripotent stem cells. Stem Cells 28, 721–733 (2010).

21. B. C.-K. Tong, F. Gubinelli, L. F. Burbulla, A. B. Harbauer, Mitochondrial specialization and signaling shape neuronal function. Trends Neurosci. 49, 141–154 (2026).

22. J. C. Iovine, S. M. Claypool, N. N. Alder, Mitochondrial compartmentalization: emerging themes in structure and function. Trends Biochem. Sci. 46, 902–917 (2021).

23. C. Lesuisse, L. J. Martin, Long-term culture of mouse cortical neurons as a model for neuronal development, aging, and death. J. Neurobiol. 51, 9–23 (2002).

24. X. Qian, Q. Shen, S. K. Goderie, W. He, A. Capela, A. A. Davis, S. Temple, Timing of CNS cell generation: a programmed sequence of neuron and glial cell production from isolated murine cortical stem cells. Neuron 28, 69–80 (2000).

25. R. Dambergs, J. Leah, C. Kidson, Selection of differentiated neurons in embryonic mouse brain cultures using arabinofuranosylcytosine. Exp. Neurol. 59, 296–303 (1978).

26. K. Venkatraman, C. T. Lee, G. C. Garcia, A. Mahapatra, D. Milshteyn, G. Perkins, K.-Y. Kim, H. A. Pasolli, S. Phan, J. Lippincott-Schwartz, M. H. Ellisman, P. Rangamani, I. Budin, Cristae formation is a mechanical buckling event controlled by the inner mitochondrial membrane lipidome. EMBO J. 42, e114054 (2023).

27. S. Thatavarthy, L. A. Abriata, F. T. P. Meireles, K. E. Zuccaro, A. Gargey Iragavarapu, G. M. Sullivan, F. R. Moss 3rd, A. Frost, M. Dal Peraro, H. Aydin, Cardiolipin dynamics promote membrane remodeling by mitochondrial OPA1. Nat. Commun. **16**, 8685 (2025).

28. T. Stephan, C. Brüser, M. Deckers, A. M. Steyer, F. Balzarotti, M. Barbot, T. S. Behr, G. Heim, W. Hübner, P. Ilgen, F. Lange, D. Pacheu-Grau, J. K. Pape, S. Stoldt, T. Huser, S. W. Hell, W. Möbius, P. Rehling, D. Riedel, S. Jakobs, MICOS assembly controls mitochondrial inner membrane remodeling and crista junction redistribution to mediate cristae formation. EMBO J., e104105 (2020).

29. E. Nathanail, E. Rolando, M. Ruwolt, I. Zaporozhets, F. Liu, C. Clementi, O. Daumke, Integrative modelling reveals the structure of the human Mic60-Mic19 subcomplex and its role as a diffusion barrier in mitochondria, bioRxiv (2026)p. 2026.01.30.702776.

30. D. A. Patten, J. Wong, M. Khacho, V. Soubannier, R. J. Mailloux, K. Pilon-Larose, J. G. MacLaurin, D. S. Park, H. Mcbride, L. Trinkle-Mulcahy, M. E. Harper, M. Germain, R. S. Slack, OPA1-dependent cristae modulation is essential for cellular adaptation to metabolic demand. EMBO J. 33, 2676–2691 (2014).

31. C. Frezza, S. Cipolat, O. M. De Brito, M. Micaroni, G. V. Beznoussenko, T. Rudka, D. Bartoli, R. S. Polishuck, N. N. Danial, B. De Strooper, L. Scorrano, OPA1 controls apoptotic cristae remodeling independently from mitochondrial fusion. Cell 126, 177–189 (2006).

32. O. Daumke, M. van der Laan, Molecular machineries shaping the mitochondrial inner membrane. Nat. Rev. Mol. Cell Biol. 26, 706–724 (2025).

33. T. E. Spikes, M. G. Montgomery, J. E. Walker, Structure of the dimeric ATP synthase from bovine mitochondria. Proc. Natl. Acad. Sci. U. S. A. 117, 23519–23526 (2020).

34. T. B. Blum, A. Hahn, T. Meier, K. M. Davies, W. Kühlbrandt, Dimers of mitochondrial ATP synthase induce membrane curvature and self-assemble into rows. Proc. Natl. Acad. Sci. U. S. A. 116, 4250–4255 (2019).

35. A. Mühleip, R. Kock Flygaard, J. Ovciarikova, A. Lacombe, P. Fernandes, L. Sheiner, A. Amunts, ATP synthase hexamer assemblies shape cristae of Toxoplasma mitochondria. Nat. Commun. 12, 120 (2021).

36. S. Dennerlein, P. Rehling, R. Richter-Dennerlein, Cytochrome c oxidase biogenesis - from translation to early assembly of the core subunit COX1. FEBS Lett. 597, 1569–1578 (2023).

37. A. Biever, P. G. Donlin-Asp, E. M. Schuman, Local translation in neuronal processes. Curr. Opin. Neurobiol. 57, 141–148 (2019).

38. C. M. Fusco, K. Desch, A. R. Dörrbaum, M. Wang, A. Staab, I. C. W. Chan, E. Vail, V. Villeri, J. D. Langer, E. M. Schuman, Neuronal ribosomes exhibit dynamic and context-dependent exchange of ribosomal proteins. Nat. Commun. 12, 6127 (2021).

39. A. Biever, C. Glock, G. Tushev, E. Ciirdaeva, T. Dalmay, J. D. Langer, E. M. Schuman, Monosomes actively translate synaptic mRNAs in neuronal processes. Science 367 (2020).

40. Z. Zhang, A. Xu, Y. Bai, Y. Chen, K. Cates, C. Kerr, A. Bermudez, T. T. Susanto, K. Wysong, F. J. García Marqués, G. P. Nolan, S. Pitteri, M. Barna, A subcellular map of translational machinery composition and regulation at the single-molecule level. Science 387, eadn2623 (2025).

41. T. Tebaldi, A. Re, G. Viero, I. Pegoretti, A. Passerini, E. Blanzieri, A. Quattrone, Widespread uncoupling between transcriptome and translatome variations after a stimulus in mammalian cells. BMC Genomics 13, 220 (2012).

42. S. N. Floor, J. A. Doudna, Tunable protein synthesis by transcript isoforms in human cells. Elife 5, e10921 (2016).

43. E. McShane, M. Couvillion, R. Ietswaart, G. Prakash, B. M. Smalec, I. Soto, A. R. Baxter-Koenigs, K. Choquet, L. S. Churchman, A kinetic dichotomy between mitochondrial and nuclear gene expression processes. Mol. Cell 84, 1541–1555.e11 (2024).

44. M. I. Love, W. Huber, S. Anders, Moderated estimation of fold change and dispersion for RNA-seq data with DESeq2. Genome Biol. 15, 550 (2014).

45. Y. Wei, Q. Miao, Q. Zhang, S. Mao, M. Li, X. Xu, X. Xia, K. Wei, Y. Fan, X. Zheng, Y. Fang, M. Mei, Q. Zhang, J. Ding, Y. Fan, M. Lu, G. Hu, Aerobic glycolysis is the predominant means of glucose metabolism in neuronal somata, which protects against oxidative damage. Nat. Neurosci. 26, 2081–2089 (2023).

46. Q. Shao, A. Khawaja, M. D. Nguyen, V. Singh, J. Zhang, Y. Liu, J. Nordin, M. Adori, C. Axel Innis, X. Castro Dopico, J. Rorbach, T cell toxicity induced by tigecycline binding to the mitochondrial ribosome. Nat. Commun. 16, 4080 (2025).

47. B. Bibel, T. Raskar, M. Couvillion, M. Lee, J. I. Kleinman, N. Takeuchi-Tomita, L. S. Churchman, J. S. Fraser, D. G. Fujimori, Context-specific inhibition of mitochondrial ribosomes by phenicol and oxazolidinone antibiotics. Nucleic Acids Res. 53, gkaf046 (2025).

48. U. Richter, K. Y. Ng, F. Suomi, P. Marttinen, T. Turunen, C. Jackson, A. Suomalainen, H. Vihinen, E. Jokitalo, T. A. Nyman, M. A. Isokallio, J. B. Stewart, C. Mancini, A. Brusco, S. Seneca, A. Lombès, R. W. Taylor, B. J. Battersby, Mitochondrial stress response triggered by defects in protein synthesis quality control. Life Sci. Alliance 2, e201800219 (2019).

49. F. P. Chabrol, S. J. Eglen, E. Sernagor, GABAergic control of retinal ganglion cell dendritic development. Neuroscience 227, 30–43 (2012).

50. B. Chattopadhyaya, G. Di Cristo, C. Z. Wu, G. Knott, S. Kuhlman, Y. Fu, R. D. Palmiter, Z. J. Huang, GAD67-mediated GABA synthesis and signaling regulate inhibitory synaptic innervation in the visual cortex. Neuron 54, 889–903 (2007).

51. T. N. Behar, C. A. Scott, C. L. Greene, X. Wen, S. V. Smith, D. Maric, Q. Y. Liu, C. A. Colton, J. L. Barker, Glutamate acting at NMDA receptors stimulates embryonic cortical neuronal migration. J. Neurosci. 19, 4449–4461 (1999).

52. B. W. Carey, L. W. S. Finley, J. R. Cross, C. D. Allis, C. B. Thompson, Intracellular α-ketoglutarate maintains the pluripotency of embryonic stem cells. Nature 518, 413–416 (2015).

53. S. Andersson, H. Bui, A. Viitanen, D. Borshagovski, E. Salminen, S. Kilpinen, A. Gebhart, E. Kuuluvainen, S. Gopalakrishnan, N. Peltokangas, M. James, K. Achim, E. Jokitalo, P. Auvinen, V. Hietakangas, P. Katajisto, Old mitochondria regulate niche renewal via α-ketoglutarate metabolism in stem cells. Nat. Metab. 7, 1344–1357 (2025).

54. S. L. Pratt, M. Zarate-Mendez, L. Koludarova, S. Jansson, M. Airavaara, I. Hlushchuk, D. Coleman, C. Heffner, R. Horvath, B. J. Battersby, R. W. Burgess, Evaluating the feasibility of gene replacement strategies to treat MTRFR deficiency. Dis. Model. Mech. 18, dmm052120 (2025).

55. W. Weraarpachai, H. Antonicka, F. Sasarman, J. Seeger, B. Schrank, J. E. Kolesar, H. Lochmüller, M. Chevrette, B. A. Kaufman, R. Horvath, E. A. Shoubridge, Mutation in TACO1, encoding a translational activator of COX I, results in cytochrome c oxidase deficiency and late-onset Leigh syndrome. Nat. Genet. 41, 833–837 (2009).

56. L. Sörensen, M. Ekstrand, J. P. Silva, E. Lindqvist, B. Xu, P. Rustin, L. Olson, N.-G. O. R. Larsson, Late-onset corticohippocampal neurodepletion attributable to catastrophic failure of oxidative phosphorylation in MILON mice. J. Neurosci. 21, 8082–8090 (2001).

57. O. Ignatenko, D. Chilov, I. Paetau, E. de Miguel, C. B. Jackson, G. Capin, A. Paetau, M. Terzioglu, L. Euro, A. Suomalainen, Loss of mtDNA activates astrocytes and leads to spongiotic encephalopathy. Nat. Commun. 9, 70 (2018).

58. P. Vanderhaeghen, F. Polleux, Developmental mechanisms underlying the evolution of human cortical circuits. Nat. Rev. Neurosci. 24, 213–232 (2023).

59. E. F. Fornasiero, S. Mandad, H. Wildhagen, M. Alevra, B. Rammner, S. Keihani, F. Opazo, I. Urban, T. Ischebeck, M. S. Sakib, M. K. Fard, K. Kirli, T. P. Centeno, R. O. Vidal, R.-U. Rahman, E. Benito, A. Fischer, S. Dennerlein, P. Rehling, I. Feussner, S. Bonn, M. Simons, H. Urlaub, S. O. Rizzoli, Precisely measured protein lifetimes in the mouse brain reveal differences across tissues and subcellular fractions. Nat. Commun. 9, 4230 (2018).

60. C. A. Changou, R. Ajoy, S.-Y. Chou, Live images of GLUT4 protein trafficking in mouse primary hypothalamic neurons using deconvolution microscopy. J. Vis. Exp., 56409 (2017).

61. M. Joensuu, R. Martínez-Mármol, P. Padmanabhan, N. R. Glass, N. Durisic, M. Pelekanos, M. Mollazade, G. Balistreri, R. Amor, J. J. Cooper-White, G. J. Goodhill, F. A. Meunier, Visualizing endocytic recycling and trafficking in live neurons by subdiffractional tracking of internalized molecules. Nat. Protoc. 12, 2590–2622 (2017).

62. H. C. Leeson, J. Aguado, C. Gómez-Inclán, H. K. Chaggar, A. T. Fard, Z. Hunter, M. F. Lavin, A. Mackay-Sim, E. J. Wolvetang, Ataxia Telangiectasia patient-derived neuronal and brain organoid models reveal mitochondrial dysfunction and oxidative stress. Neurobiol. Dis. 199, 106562 (2024).

63. L. Wang, U. Das, D. A. Scott, Y. Tang, P. J. McLean, S. Roy, Α-synuclein multimers cluster synaptic vesicles and attenuate recycling. Curr. Biol. 24, 2319–2326 (2014).

64. X. L. H. Yong, M. A. Cousin, V. Anggono, PICK1 Controls Activity-Dependent Synaptic Vesicle Cargo Retrieval. Cell reports 33 (2020).

65. M. Joensuu, R. Martínez-Mármol, M. Mollazade, P. Padmanabhan, F. A. Meunier, “Single-molecule imaging of recycling synaptic vesicles in live neurons” in Neuromethods (Springer US, New York, NY, 2020)Neuromethods, pp. 81–114.

66. E. Jokitalo, N. Cabrera-Poch, G. Warren, D. T. Shima, Golgi clusters and vesicles mediate mitotic inheritance independently of the endoplasmic reticulum. J. Cell Biol. 154, 317–330 (2001).

67. I. Belevich, M. Joensuu, D. Kumar, H. Vihinen, E. Jokitalo, Microscopy Image Browser: A Platform for Segmentation and Analysis of Multidimensional Datasets. PLoS Biol. 14, e1002340 (2016).

68. I. Belevich, E. Jokitalo, DeepMIB: User-friendly and open-source software for training of deep learning network for biological image segmentation. PLoS Comput. Biol. 17, e1008374 (2021).

69. D. Boassa, T. J. Deerinck, E. A. Bushong, A. Thor, M. Ellisman, Preparation of cultured cells for serial block face scanning electron microscopy (SBEM) v1, *protocols.io* (2022). 10.17504/protocols.io.b5naq5ae.

70. T. S. Batth, M. X. Tollenaere, P. Rüther, A. Gonzalez-Franquesa, B. S. Prabhakar, S. Bekker-Jensen, A. S. Deshmukh, J. V. Olsen, Protein aggregation capture on microparticles enables multipurpose proteomics sample preparation. Mol. Cell. Proteomics 18, 1027–1035 (2019).

71. 71. S. Jalil, T. Keskinen, J. Juutila, R. Sartori Maldonado, L. Euro, A. Suomalainen, R. Lapatto, E. Kuuluvainen, V. Hietakangas, T. Otonkoski, M. E. Hyvönen, K. Wartiovaara, Genetic and functional correction of argininosuccinate lyase deficiency using CRISPR adenine base editors. Am. J. Hum. Genet. **111**, 714–728 (2024).

72. B. MacLean, D. M. Tomazela, N. Shulman, M. Chambers, G. L. Finney, B. Frewen, R. Kern, D. L. Tabb, D. C. Liebler, M. J. MacCoss, Skyline: an open source document editor for creating and analyzing targeted proteomics experiments. Bioinformatics **26**, 966–968 (2010).

73. R. Awadhpersad, C. B. Jackson, High-resolution respirometry to assess bioenergetics in cells and tissues using chamber- and plate-based respirometers. J. Vis. Exp., doi: 10.3791/63000 (2021).

